# Stage-resolved remodeling of cell surface RNAs and RNA-associated N-glycans shape sperm maturation and macrophage interaction

**DOI:** 10.64898/2026.12.06.770716

**Authors:** Muhammad Naveed, Jiuyu Jin, Xiao Jiang, Yao Wu, Xiaoyu Fang, Chu Xu, Jiayuan Wang, Islam Uddin, Jiaqi Zou, Yuzhang Zhu, Zhaokang Shen, Wenqing Li, Xuemei Xing, Haoyang Qu, Qiaosheng Pu, Xiaojun Qian, Lulu Hu, Yixuan Xie, Jianqiang Bao

## Abstract

Mammalian spermatogenesis entails extensive remodeling of intracellular RNAs and the cell surface glycocalyx, yet whether RNA constitutes a developmentally regulated component of the male germ cell surface remains unclear. Here, we delineate cell surface RNA (csRNA) landscapes and RNA-associated glycan signatures across mouse spermatocytes, round spermatids, and cauda sperm using live imaging, proximity labeling, sequencing, glycomics, and functional assays. Live anti-J2 labeling identifies RNase-sensitive surface-accessible RNAs, whereas lectin-directed proximity labeling positions csRNAs within glycocalyx microdomains. AMOUR-sequencing reveals stage-resolved csRNA remodeling, with cauda sperm exhibiting a markedly expanded repertoire that partially overlaps with intracellular sperm, cytoplasmic droplet, and epididymosomal small RNAs. GlycanDIA mass spectrometry further demonstrates remodeling of small RNA-associated N-glycans during the spermatocyte-to-spermatid transition. Functionally, acute csRNA depletion reduces sperm association with primary macrophages, and *in vitro* capacitation rapidly diminishes sperm csRNAs, establishing surface RNA remodeling as a dynamic regulator of sperm interaction states.

**Highlights:**

- Male germ cells harbor glycan-proximal, developmentally remodeled cell surface RNAs (csRNAs)
- Cauda sperm expand their csRNA repertoire during maturation and shed it upon capacitation
- Small RNA-associated N-glycans remodel during the spermatocyte-to-spermatid transition
- Sperm csRNAs serve as a alternative source of sperm-borne RNAs involved in epigenetic inheritance, in addition to epididymosome and cytoplasmic droplets (CDs)
- Depleting sperm csRNAs reduces macrophage association, linking remodeling to tract transit

**In Brief:** Naveed et al. identify glycan-proximal cell surface RNAs (csRNAs) as a dynamic layer of the mouse male germline. Germ cell csRNAs and RNA-associated N-glycans remodel across spermatogenesis and epididymal maturation, while capacitation depletes sperm csRNAs and acute csRNA removal reduces macrophage association, linking sperm csRNA dynamics to origin of sperm-borne RNAs related to epigenetic inheritance and fertilization competence.

**Graphical Abstract:** 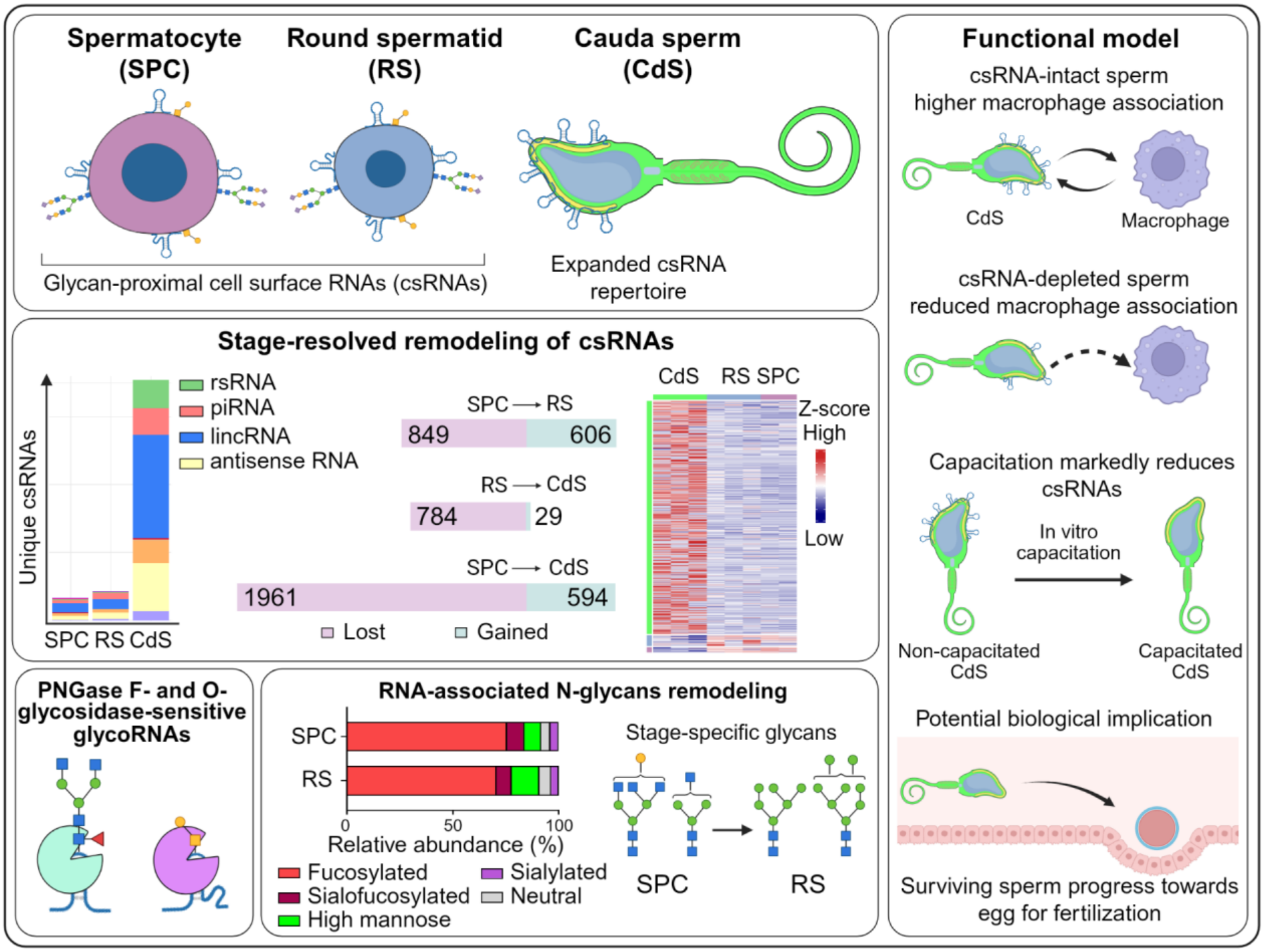

## Introduction

Spermatogenesis is a highly ordered differentiation program that transforms spermatogonial stem cells into specialized spermatozoa capable of fertilization. This process requires coordinated transcriptional and post-transcriptional regulation alongside extensive remodeling of germ cell interactions with Sertoli cells and the surrounding somatic niche.^1,2^ During meiosis and spermiogenesis, developing germ cells undergo pronounced changes in morphology and plasma membrane composition as they acquire the molecular features required for sperm function.^3-5^ Thus, remodeling of the germ cell surface is integral to male germ cell differentiation.

RNA constitutes a second highly dynamic molecular layer of the male germline. Mature sperm deliver a diverse RNA payload to the oocyte at fertilization,^6,7^ and this repertoire is extensively remodeled during spermatogenesis and epididymal maturation, including changes in piRNAs, tsRNAs, miRNAs, and RNA modifications.^8-13^ Sperm-borne small RNAs can modulate early embryonic gene expression and contribute to the intergenerational transmission of paternal environmental information.^9,14-18^ Although the routes of soma-to-germline RNA transfer remain actively investigated, these findings underscore the developmental plasticity of sperm-borne RNAs.

In parallel, the male germ cell surface undergoes extensive glycan remodeling. Developing germ cells and mature sperm possess a complex glycocalyx that governs cell adhesion, signaling, epididymal maturation, and transit through the female reproductive tract.^19-21^ Within the testis, carbohydrate-dependent germ cell-Sertoli cell interactions support adhesion and survival, and disrupting N-glycan processing impairs these interactions and male fertility.^22-24^ Importantly, sperm surface remodeling continues after epididymal maturation: during capacitation, sperm shed a fraction of surface sialic acids and other glycocalyx components, and perturbing this remodeling impairs capacitation-associated signaling and zona pellucida binding.^25^ Within the female reproductive tract, this remodeled surface also encounters an immune-active microenvironment. Sperm elicit post-mating uterine inflammatory signaling and leukocyte recruitment in mice,^26^ while sperm surface sialylation modulates survival and susceptibility to macrophage-mediated clearance.^27^

Recent discoveries have revealed an unexpected interface between RNA biology and glycobiology. Diverse RNA classes reside on the extracellular face of mammalian cells,^28^ and small noncoding RNAs can carry covalently attached N-glycans and be displayed on the surface of living cells as glycoRNAs,^29^ with the modified nucleoside acp³U identified as an N-glycan attachment site.^30^ Moreover, cell surface RNAs (csRNAs) can organize with RNA-binding proteins (RBPs) and heparan sulfate into functional surface assemblies^31-33^ that mediate neutrophil-endothelial interactions,^34^ immune-evasive efferocytosis,^35^ growth factor signaling,^31^ and monocyte innate immune activation.^36^

Despite these advances, whether csRNA and glycoRNA biology extend to the male germline, whether germ cell csRNAs remodel during differentiation and capacitation, and whether sperm csRNAs regulate cellular interactions remain unknown. Here, we combined live anti-J2 immunolabeling, lectin-directed proximity labeling, and AMOUR-sequencing to define stage-resolved csRNA landscapes across mouse spermatocytes (SPC), round spermatids (RS), and cauda sperm (CdS), and applied AquIRE and GlycanDIA mass spectrometry (MS) to characterize RNA-associated glycan signatures. Together with functional co-culture and capacitation assays, our findings establish csRNAs as a developmentally dynamic component of the male germ cell surface interface that links post-testicular maturation and capacitation to sperm-macrophage interactions, and suggest that the sperm csRNAs serve as another source of sperm-borne RNAs epigenetically involved in inheritance of acquired traits.

## Results

### Cell surface-accessible RNAs are present on testicular germ cells and cauda sperm

To determine whether male germ cells harbor RNA epitopes accessible on intact plasma membranes, we performed live, non-permeabilized immunolabeling using the double-stranded RNA (dsRNA)-binding monoclonal antibody J2, which selectively recognizes A-form RNA duplex structures^37-39^ and detects a subset of csRNAs on somatic cells.^29,40^ Freshly isolated testicular germ cells and cauda sperm (CdS) were stained with J2 under cold conditions with or without RNase A pretreatment as a specificity control (Figure 1A).

**Figure 1.**
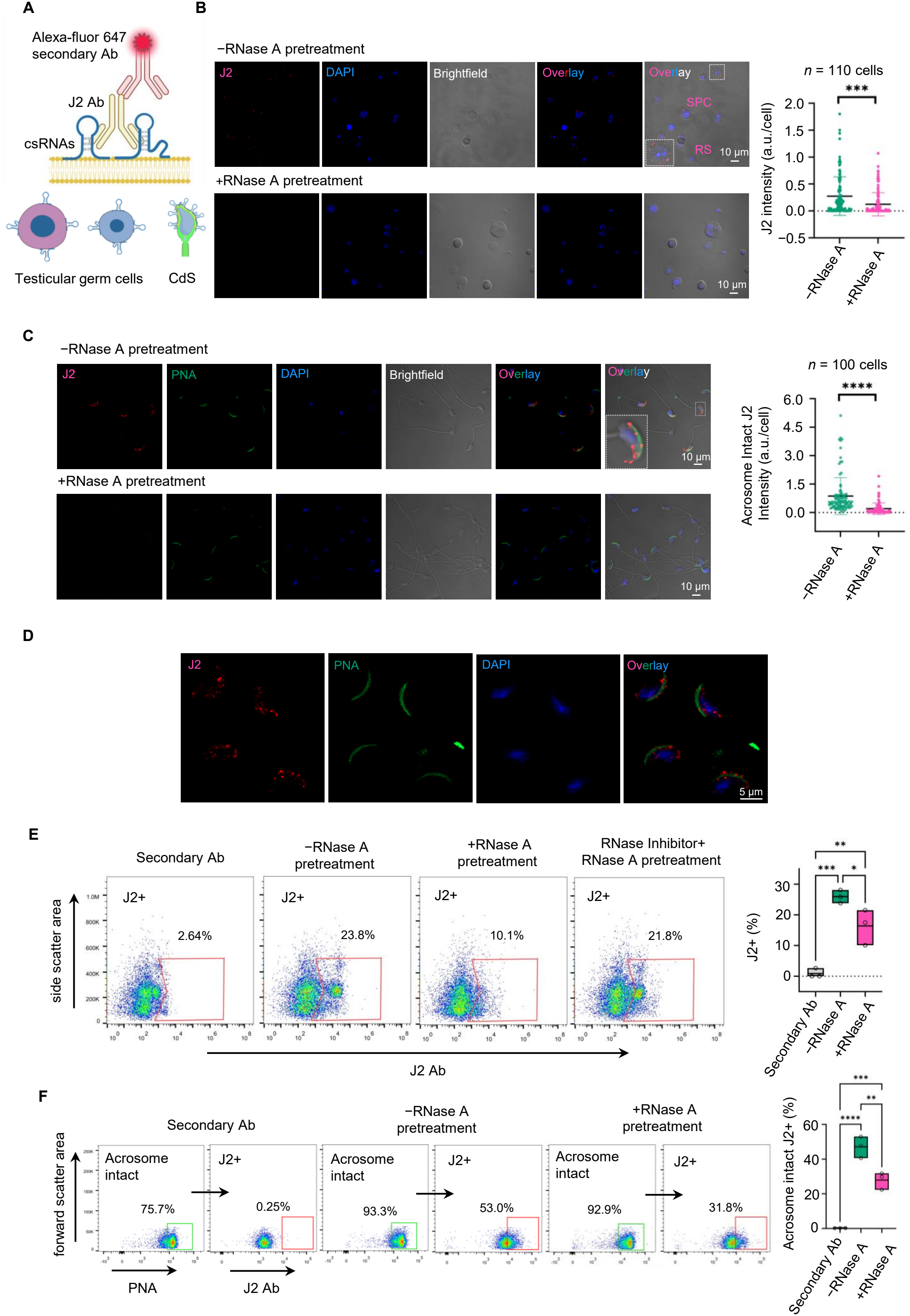
Live anti-dsRNA J2 immunolabeling reveals cell surface-accessible RNA epitopes on testicular germ cells and cauda sperm. (A) Schematic of live cell surface RNA (csRNA) labeling on intact, non-permeabilized testicular germ cells and cauda sperm (CdS) using the anti-dsRNA J2 monoclonal antibody (Ab) and Alexa Fluor 647-conjugated secondary Ab. Created with BioRender.com. (B) Representative confocal images of live J2-labeled testicular germ cells (red) counterstained with DAPI (blue), with or without RNase A pretreatment. Insets show magnified views. Single-cell quantification of J2 fluorescence intensity (arbitrary units, a.u.) is shown on the right; *n* indicates the number of cells analyzed. SPC, spermatocyte; RS, round spermatid. (C) Representative confocal images of live J2-labeled CdS (red) co-stained with PNA (green, acrosome) and DAPI (blue), with or without RNase A pretreatment. Insets show magnified views. Single-cell quantification of J2 fluorescence intensity (a.u.) within PNA⁺ (acrosome-intact) sperm is shown on the right; *n* indicates the number of cells analyzed. (D) High-resolution Airyscan confocal images showing punctate J2 signal localized along the surface of an acrosome-intact CdS head. (E) Flow-cytometric analysis and quantification of the J2⁺ population in live testicular germ cells left untreated or pretreated with RNase A alone or RNase A pre-incubated with RNase inhibitor. The J2⁺ gate (red) was defined using a secondary-Ab-only control. (F) Flow-cytometric analysis and quantification of the J2⁺ fraction within PNA⁺ acrosome-intact CdS with or without RNase A pretreatment. Data in (B), (C), (E), and (F) represent three independent experiments and are shown as mean ± SD. Statistical significance was determined by unpaired two-tailed Student’s *t*-test (B and C) or one-way ANOVA with multiple comparisons (E and F). * *p* < 0.05; ** *p* < 0.01; *** *p* < 0.001; **** *p* < 0.0001. See also Figure S1.

Because CdS are susceptible to *ex vivo* membrane damage and spontaneous acrosomal exocytosis, we first verified preparation integrity prior to surface labeling. Eosin-Nigrosin staining confirmed high sperm vitality (Figures S1A and S1D), whereas hypo-osmotic swelling (HOS) coupled with Coomassie Brilliant Blue R-250 staining^41,42^ and peanut agglutinin (PNA)-488 staining confirmed intact plasma membranes and acrosomes (Figures S1B-S1D). For testicular germ cells, trypan blue exclusion demonstrated that viability remained >80% throughout the 120-min labeling workflow and did not differ between untreated and RNase A-pretreated conditions (Figures S1E and S1F).

Confocal microscopy of J2-labeled live cells revealed discrete punctate fluorescence enriched along the cell periphery of immature testicular germ cells, including SPC and RS (Figure 1B). In CdS, J2 fluorescence was robust and concentrated on the sperm head surface, positioned adjacent to—and partially overlapping with—the PNA-defined acrosomal domain (Figures 1C and 1D). RNase A pretreatment substantially diminished J2 fluorescence in both testicular germ cells and CdS (Figures 1B and 1C), indicating that a major fraction of the J2-reactive epitope is RNase-sensitive.

Flow cytometry provided an orthogonal population-level measurement of surface J2 reactivity. Using a secondary-antibody-only control to define the J2⁺ gate, testicular germ cells exhibited a distinct J2⁺ subpopulation (∼24%) that was reduced by RNase A pretreatment (∼10%) but preserved when RNase A was pre-incubated with RNase inhibitor (∼22%) (Figure 1E). For CdS, J2 reactivity was quantified within the acrosome-intact PNA⁺ population, which remained unchanged following RNase A treatment (∼93% versus ∼93%). Within PNA⁺ sperm, untreated samples displayed a prominent J2⁺ subpopulation (∼53%) that decreased markedly upon RNase A pretreatment (∼32%) (Figure 1F). Thus, both immature testicular germ cells and mature CdS display an external, RNase-sensitive J2-reactive RNA layer.

### Lectin-directed proximity labeling captures glycan-proximal csRNAs in testicular germ cells

To test whether germ cell csRNAs reside within a glycan-rich outer-leaflet microenvironment, we applied lectin-directed proximity labeling,^29^ in which biotinylated lectins recruit streptavidin-horseradish peroxidase (strep-HRP) to catalyze H₂O₂-dependent biotin-aniline (Btn-aniline) labeling of proximal RNAs (Figure 2A). We used three lectins with distinct glycan specificities: wheat germ agglutinin (WGA; GlcNAc and sialylated N-glycans), *Maackia amurensis* lectin II (MAAII; α2,3-linked sialic acids), and PNA (Galβ1-3GalNAc T-antigen core of mucin-type O-glycans).^29,43-46^

**Figure 2.**
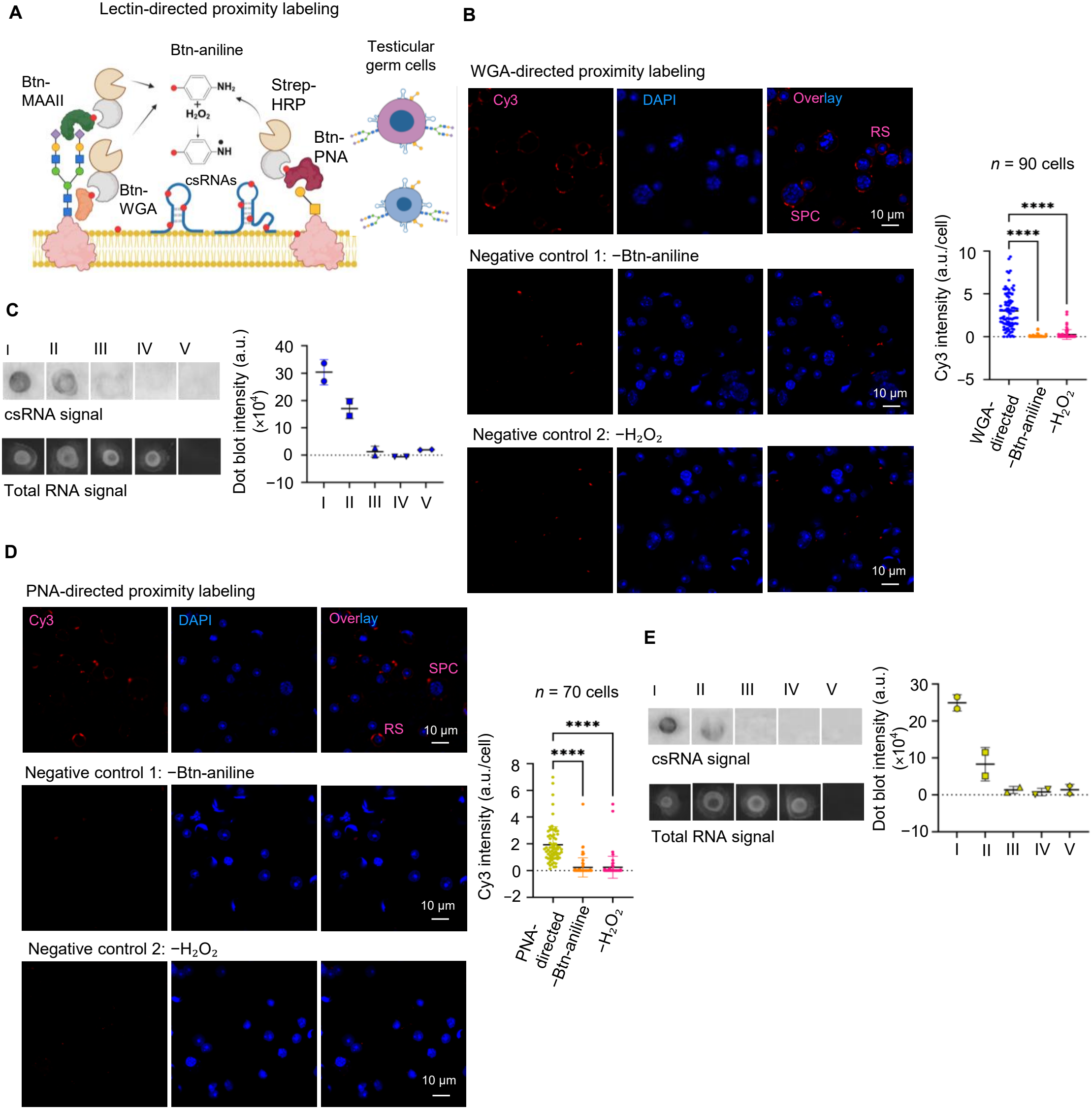
Lectin-directed proximity labeling captures glycan-proximal csRNAs in testicular germ cells. (A) Schematic of lectin-directed proximity labeling in testicular germ cells. Biotinylated lectins (Btn-WGA, Btn-PNA, or Btn-MAAII) bind cell surface glycans and recruit streptavidin-HRP (strep-HRP), which catalyzes H₂O₂-dependent covalent biotinylation of proximal csRNAs by biotin-aniline (Btn-aniline) for downstream strep-Cy3 immunofluorescence (IF) or strep-HRP dot blot analysis. Created with BioRender.com. (B) Representative confocal images and single-cell fluorescence quantification (a.u.) of testicular germ cells following Btn-WGA-directed proximity labeling (strep-Cy3, red; DAPI, blue) compared with −Btn-aniline and −H₂O₂ omission controls. *n* indicates the number of cells analyzed. SPC, spermatocyte; RS, round spermatid. (C) RNA dot blot detection and background-subtracted integrated density quantification (a.u.) of biotinylated csRNAs recovered from WGA-directed labeling: I, 20 μg RNA; II, 10 μg RNA; III, 20 μg RNA (−Btn-aniline); IV, 20 μg RNA (−H₂O₂); V, 20 μg RNA treated with MNase. UV imaging of total RNA serves as a loading control. (D) Representative confocal images and single-cell fluorescence quantification (a.u.) of testicular germ cells following Btn-PNA-directed proximity labeling, as in (B). (E) RNA dot blot detection and quantification of biotinylated csRNAs recovered from PNA-directed labeling across conditions I-V, as in (C). Confocal data represent three independent experiments (mean ± SD; one-way ANOVA with multiple comparisons; **** *p* < 0.0001). Dot blot data represent two independent experiments (mean ± SD). See also Figure S2.

Immunofluorescence detection using streptavidin-Cy3 (strep-Cy3) showed that WGA- and MAAII-directed labeling generated continuous peripheral signal in HeLa cells (Figure S2A) and discrete punctate or discontinuous patches on testicular germ cells (Figure 2B; Figure S2C). PNA-directed labeling produced a comparable punctate distribution on testicular germ cells (Figure 2D). Omission of either Btn-aniline (−Btn-aniline) or H₂O₂ (−H₂O₂) reduced Cy3 fluorescence to near background across all conditions (Figures 2B and 2D; Figures S2A and S2C), confirming dependence on activated HRP proximity chemistry.

To verify covalent biotinylation of RNA, total RNA was extracted and analyzed by blotting. Semi-dry northern blotting yielded a strong chemiluminescent signal in Btn-WGA-labeled HeLa cells that was absent in −Btn-aniline and −H₂O₂ controls, whereas testicular germ cell RNA remained near background even at 40 μg input (Figure S2B), likely reflecting lower csRNA abundance during late spermatogenic chromatin compaction^47,48^ and/or partial shedding during enzymatic seminiferous tubule dissociation. Using a higher-sensitivity RNA dot blot assay,^49^ all three lectins (WGA, PNA, and MAAII) produced clear, input-dependent chemiluminescent signals (20 μg > 10 μg) in testicular germ cell RNA that were abolished in −Btn-aniline and −H₂O₂ controls and reduced to baseline by micrococcal nuclease (MNase) digestion (Figures 2C and 2E; Figure S2D). Note that applying lectin-HRP proximity labeling to CdS induced H₂O₂-triggered acrosomal exocytosis and high nonspecific tail-associated streptavidin background; consequently, subsequent sperm surface analyses relied on orthogonal fixation-based and purified-RNA workflows. Together, these results demonstrate that testicular germ cells harbor glycan-proximal, nuclease-sensitive csRNAs.

### AMOUR-sequencing reveals stage-resolved remodeling of csRNA landscapes across spermatogenesis

Because germ cell csRNAs are low-abundance and CdS are sensitive to *ex vivo* activation, we profiled global csRNA landscapes using AMOUR (in situ amplification of outer membrane surface RNA), which fixes intact, non-permeabilized cells (>95% viability) immediately upon isolation and performs in situ T7-based linear amplification of outer-membrane RNAs (Figure 3A).^50,51^

**Figure 3.**
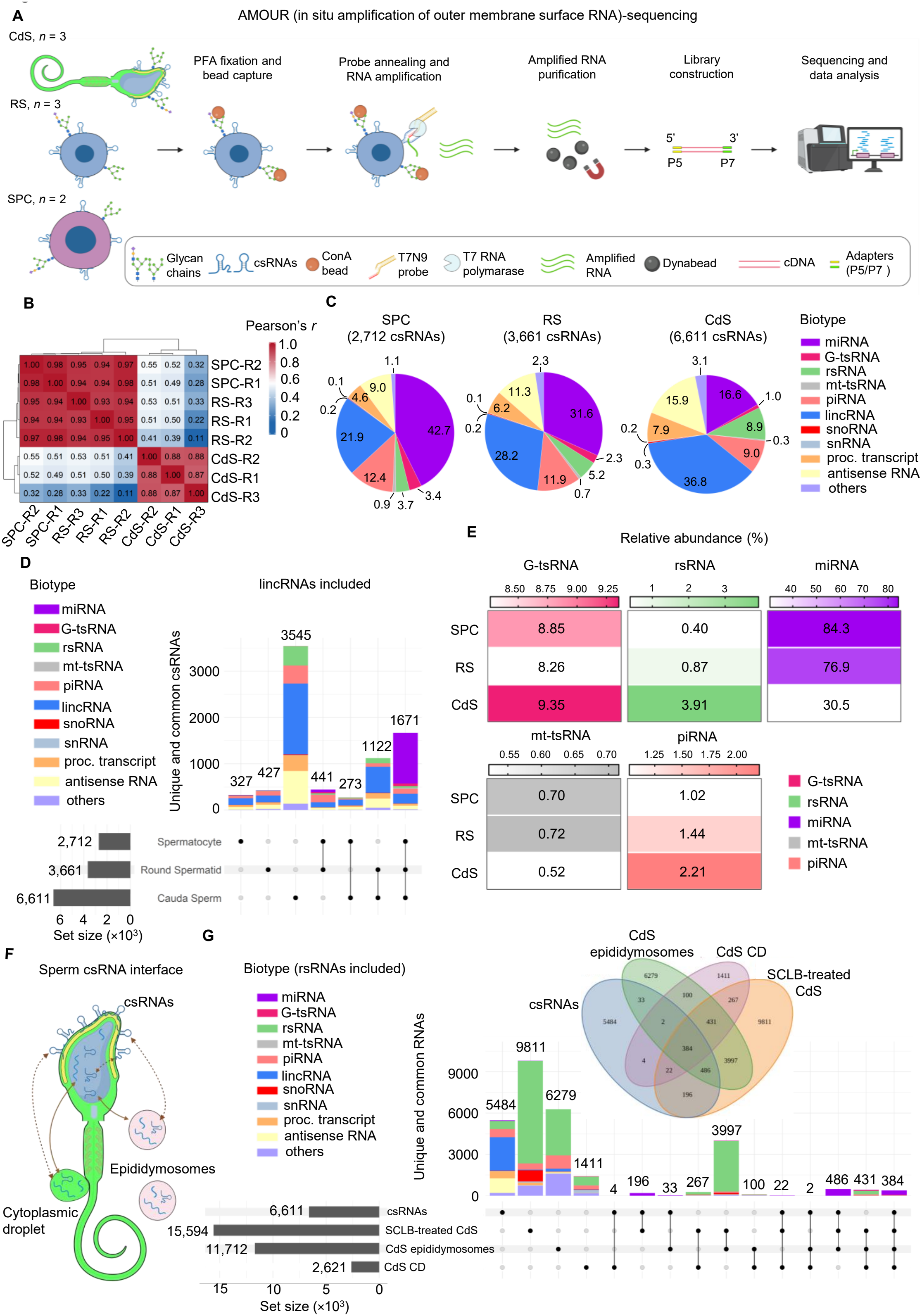
AMOUR-sequencing resolves stage-specific csRNA landscapes across spermatocytes, round spermatids, and cauda sperm. (A) Schematic of AMOUR-sequencing workflow. Non-permeabilized spermatocytes (SPC; *n* = 2), round spermatids (RS; *n* = 3), and cauda sperm (CdS; *n* = 3) were fixed, captured on concanavalin A (ConA)-coated magnetic beads, annealed with T7N9 primers, linearly amplified with T7 RNA polymerase, and sequenced. Created with BioRender.com. (B) Hierarchical clustering and Pearson correlation heatmap of csRNA abundance profiles across SPC, RS, and CdS calculated from log₂(RPM + 1) values (pairwise RPM > 1). (C) Pie charts depicting the biotype distribution of csRNAs consistently detected across all biological replicates within SPC, RS, and CdS, with total detected csRNA counts indicated above each chart. (D) UpSet plot showing intersections of consistently detected csRNAs across SPC, RS, and CdS (including lincRNAs), stacked by RNA biotype. (E) Heatmap tiles showing the relative abundance (% of total summed RPM) of major csRNA biotypes across SPC, RS, and CdS. Color scales are independently normalized per row. (F) Model positioning sperm csRNAs as an extracellular surface interface connected to intracellular sperm RNAs, cytoplasmic droplets (CDs), and epididymosomes. Solid arrows indicate established pathways; dashed arrows denote putative exchanges supported by sequence overlap. Created with BioRender.com. (G) UpSet plot and Venn diagram illustrating sequence overlap among CdS csRNAs, SCLB-treated cauda sperm RNAs, purified CD RNAs,^13^ and cauda epididymosomal RNAs,^12^ including rsRNAs. See also Figures S3-S5 and Table S3.

Pairwise scatter plots and hierarchical clustering of log₂(RPM + 1) profiles demonstrated strong biological replicate reproducibility within SPC (*r* ≈ 0.87-0.98), RS (*r* ≈ 0.93-0.98), and CdS (Figure 3B; Figure S3A). While SPC and RS clustered closely together (*r* ≈ 0.93-0.98), CdS formed a distinct branch with markedly lower correlation to testicular germ cells (*r* ≈ 0.11-0.55) (Figure 3B). Biotype-resolved correlation analyses revealed that genomic tRNA-derived small RNAs (G-tsRNAs) were highly conserved across all three stages, miRNAs were conserved between SPC and RS but diverged in CdS, and rRNA-derived small RNAs (rsRNAs) and piRNAs exhibited pronounced stage-dependent divergence (Figure S3B).

SPORTS read-length profiling^52^ showed reproducible distributions across ∼18-45 nt in SPC and RS, whereas CdS exhibited higher normalized abundance and a prominent ∼36-nt unannotated peak (Figure S4). Retaining RNAs consistently detected across all biological replicates (RPM ≥ 5 in at least one replicate) revealed progressive repertoire expansion from 2,712 csRNAs in SPC to 3,661 in RS and 6,611 in CdS (Figure 3C; Figure S5A; Table S3). miRNAs comprised the largest biotype fraction by count in SPC (42.7%) and RS (31.6%)—consistent with rich intracellular miRNA pools in testicular germ cells^53,54^—but decreased proportionally to 16.6% in CdS due to expansion of other classes. Conversely, long intergenic noncoding RNA (lincRNA)-derived csRNAs expanded from 21.9% in SPC to 28.2% in RS and 36.8% in CdS, becoming the largest biotype in mature sperm, paralleling dynamic lncRNA expression in late spermatogenesis and sperm. ^55-57^ Antisense RNAs similarly increased from 9.0% to 15.9%, while piRNAs remained substantial across all stages. UpSet intersection analysis identified a conserved core of 1,671 csRNAs shared across SPC, RS, and CdS (predominantly miRNAs), alongside 3,545 CdS-specific csRNAs and 1,122 shared between RS and CdS (Figure 3D; Table S3). Excluding lincRNAs reduced the CdS-specific subset from 3,545 to 2,018 and the RS-CdS intersection from 1,122 to 559, while preserving a 1,458-RNA core across all three stages (Figure S5B; Table S3). By summed relative abundance (RPM), miRNAs accounted for 84.3% and 76.9% of the selected csRNA pool in SPC and RS, respectively, but dropped to 30.5% in CdS as rsRNAs and piRNAs expanded (Figure 3E). Transcript-level abundance distributions further confirmed significant upward shifts in CdS across rsRNAs, mt-tsRNAs, piRNAs, lincRNAs, snoRNAs, and snRNAs, whereas miRNAs and G-tsRNAs maintained stable median distributions (Figure S5C and S5D).

To position sperm csRNAs relative to known sperm-associated RNA compartments, we re-analyzed published small RNA-seq datasets from somatic cell lysis buffer (SCLB)-treated cauda sperm, purified cauda cytoplasmic droplets (CDs),^13^ and cauda epididymosomes^12^ using identical SPORTS parameters. Of the 6,611 CdS csRNAs, 1,127 overlapped with at least one sperm-associated RNA pool, including 384 shared across all four datasets and 486 shared with SCLB-treated sperm and CDs, enriched in miRNAs and G-tsRNAs (Figures 3G and 3H). Excluding rsRNAs yielded 4,897 csRNA-only species while retaining the 384-RNA four-way core (Figure S5E). Notably, the csRNA-only fraction was enriched in lincRNAs, likely reflecting both surface partitioning and the size-selection constraints (<200 nt) of conventional small RNA libraries relative to long-RNA sperm and epididymosomal transcriptomes.^57-59^

### Directional remodeling and coordinated rRNA/tRNA modules during germ cell maturation

Principal-component analysis (PCA) separated CdS from testicular germ cells along PC1 (50.2% variance), whereas SPC and RS clustered closely (Figure 4A). Differential abundance analysis (edgeR quasi-likelihood F-test; *p* < 0.05, |log₂FC| > 2) identified 606 gained and 849 lost csRNAs during the SPC to RS transition, 29 gained and 784 lost during RS to CdS, and 594 gained and 1,961 lost between SPC and CdS (Figure 4B; Figure S6; Table S4). Only 75 of the 606 csRNAs gained during SPC to RS were subsequently lost during RS to CdS (Figure 4C), and only 14 of the 849 lost during SPC to RS were regained during RS to CdS (Figure 4D), demonstrating that germline csRNA remodeling is highly directional rather than transient.

**Figure 4.**
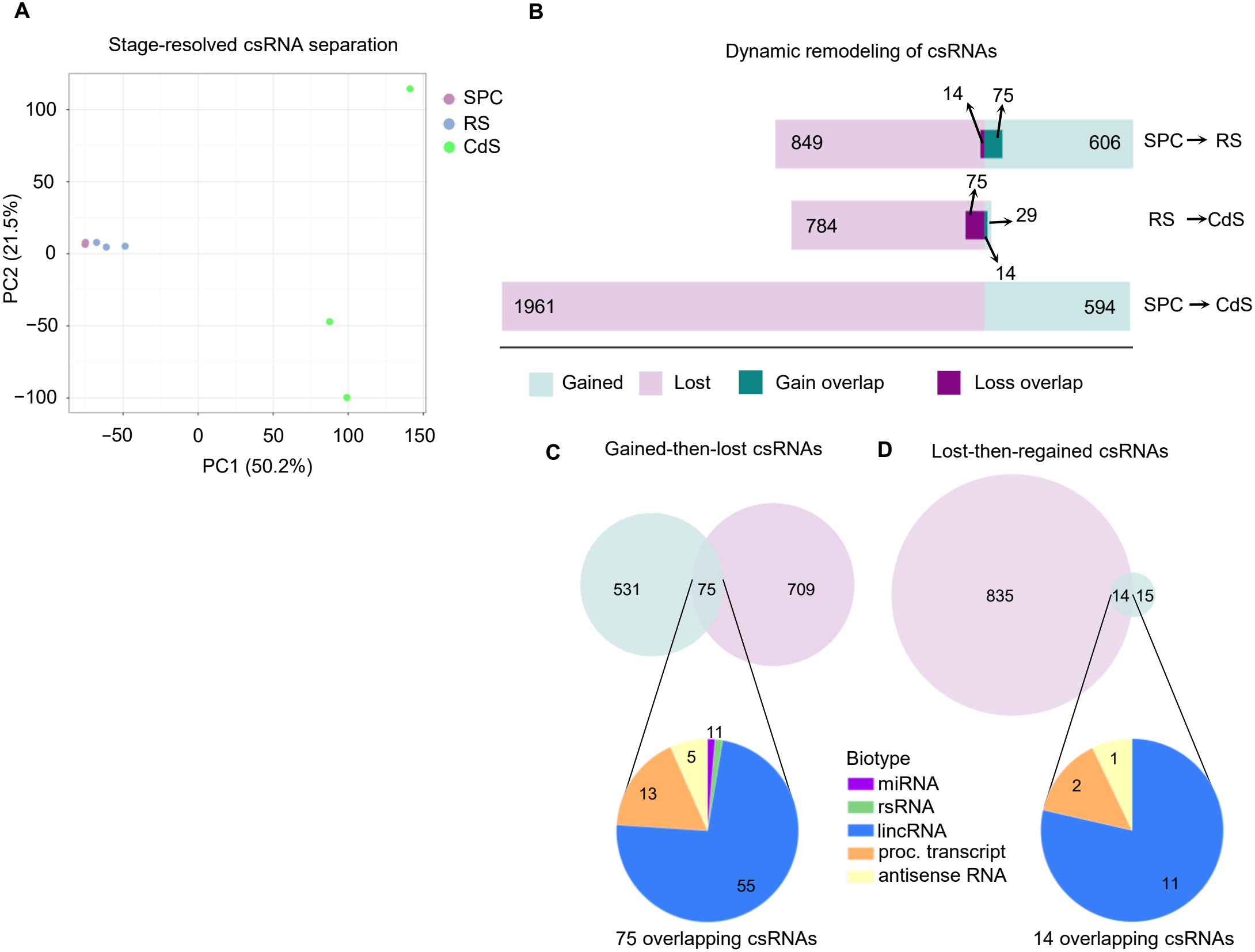
Directional remodeling of csRNAs during male germ cell differentiation. (A) Principal-component analysis (PCA) of log₂(RPM + 1) csRNA abundance profiles across biological replicates of SPC (*n* = 2), RS (*n* = 3), and CdS (*n* = 3). (B) Diverging bar plots showing significantly gained and lost csRNAs across the SPC→RS, RS→CdS, and SPC→CdS transitions (edgeR quasi-likelihood *F*-test, *p* < 0.05 and |log₂FC| > 2). Dark segments denote csRNAs exhibiting sequential gain-then-loss or loss-then-regain dynamics. (C) Venn diagram of csRNAs gained during SPC→RS (606 total) versus lost during RS→CdS (784 total), with the biotype breakdown of the 75 overlapping transient csRNAs. (D) Venn diagram of csRNAs lost during SPC→RS (849 total) versus gained during RS→CdS (29 total), with the biotype breakdown of the 14 overlapping csRNAs. See also Figure S6 and Table S4.

Mapping rsRNA reads across rRNA loci revealed conserved region- and length-restricted profiles across 5S, 5.8S, 18S, and 28S rRNAs in SPC and RS, whereas CdS exhibited pronounced enrichment of 5S rRNA fragments and discrete mitochondrial 12S and 16S rRNA peaks (Figure 5A; Figures S7A and S7B). Spearman correlation clustering of genomic and mitochondrial tsRNAs and rsRNAs resolved a distinct co-abundance module significantly enriched for all seven detected rRNA categories (5S, 5.8S, 12S, 16S, 18S, 28S, and 45S; Fisher’s exact test, *p* = 7.7 × 10⁻⁵) alongside specific tsRNAs (Figure 5B; Figure S8; Table S5).

**Figure 5.**
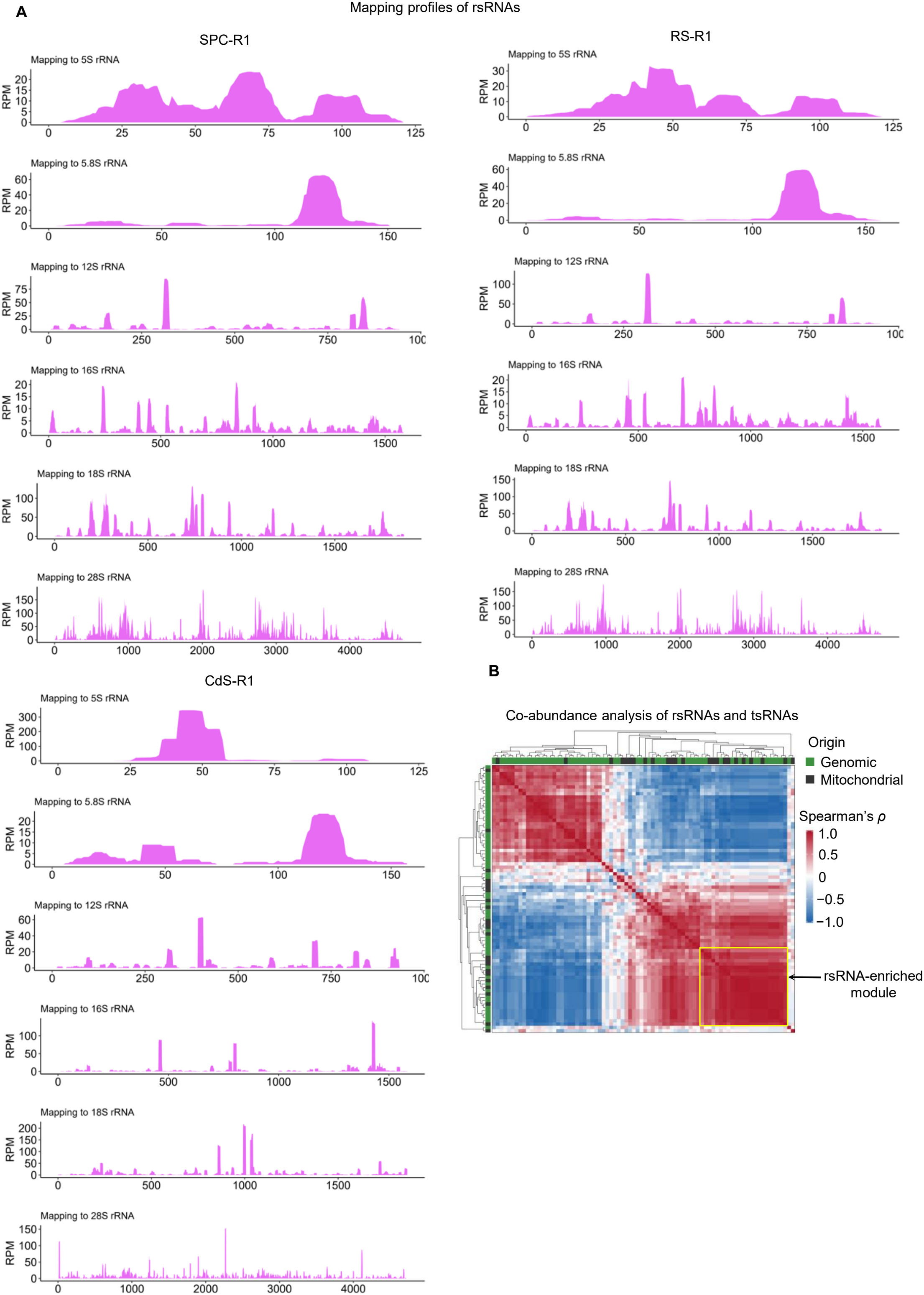
rRNA-derived csRNAs undergo stage-specific redistribution and form a coordinated co-abundance module. (A) RPM-normalized SPORTS coverage profiles of rsRNAs mapped across nuclear (5S, 5.8S, 18S, 28S) and mitochondrial (12S, 16S) rRNA categories in SPC, RS, and CdS. (B) Spearman correlation matrix of G-tsRNA, mt-tsRNA, and rsRNA abundance profiles across all replicates of SPC (*n* = 2), RS (*n* = 3), and CdS (*n* = 3). The boxed region highlights a co-abundance module significantly enriched for all seven rRNA categories (Fisher’s exact test, *p* = 7.7 × 10⁻⁵). See also Figures S7 and S8 and Table S5.

Global Z-score heatmaps further separated a CdS-enriched csRNA module from a testicular-stage-associated module containing germ cell-regulatory miRNAs such as miR-184 and miR-293^60-62^, a partitioning that persisted when lincRNAs were excluded (Figure 6A; Figure S9A; Table S6). Family-level profiling of G-tsRNAs and mt-tsRNAs revealed selective enrichment of G-tsRNA-Trp, G-tsRNA-Arg, and G-tsRNA-iMet, as well as mt-tsRNA-Ser, mt-tsRNA-Cys, and mt-tsRNA-Phe in CdS, whereas G-tsRNA-Val/Gly/Glu and mt-tsRNA-Leu/Met/Pro predominated in SPC and RS (Figures 6B and 6C; Figure S9B; Table S6), consistent with regulated post-testicular tsRNA remodeling.^11,13,18,63-65^ Gene Ontology (GO) analysis of csRNA-associated loci showed conserved enrichment across all three stages for miRNA-mediated post-transcriptional silencing, RISC/3′-UTR binding, extracellular vesicles/exosomes, and germline developmental pathways (LIF, Wnt, BMP/SMAD signaling) (Figure 6D; Figure S9C; Table S6).

**Figure 6.**
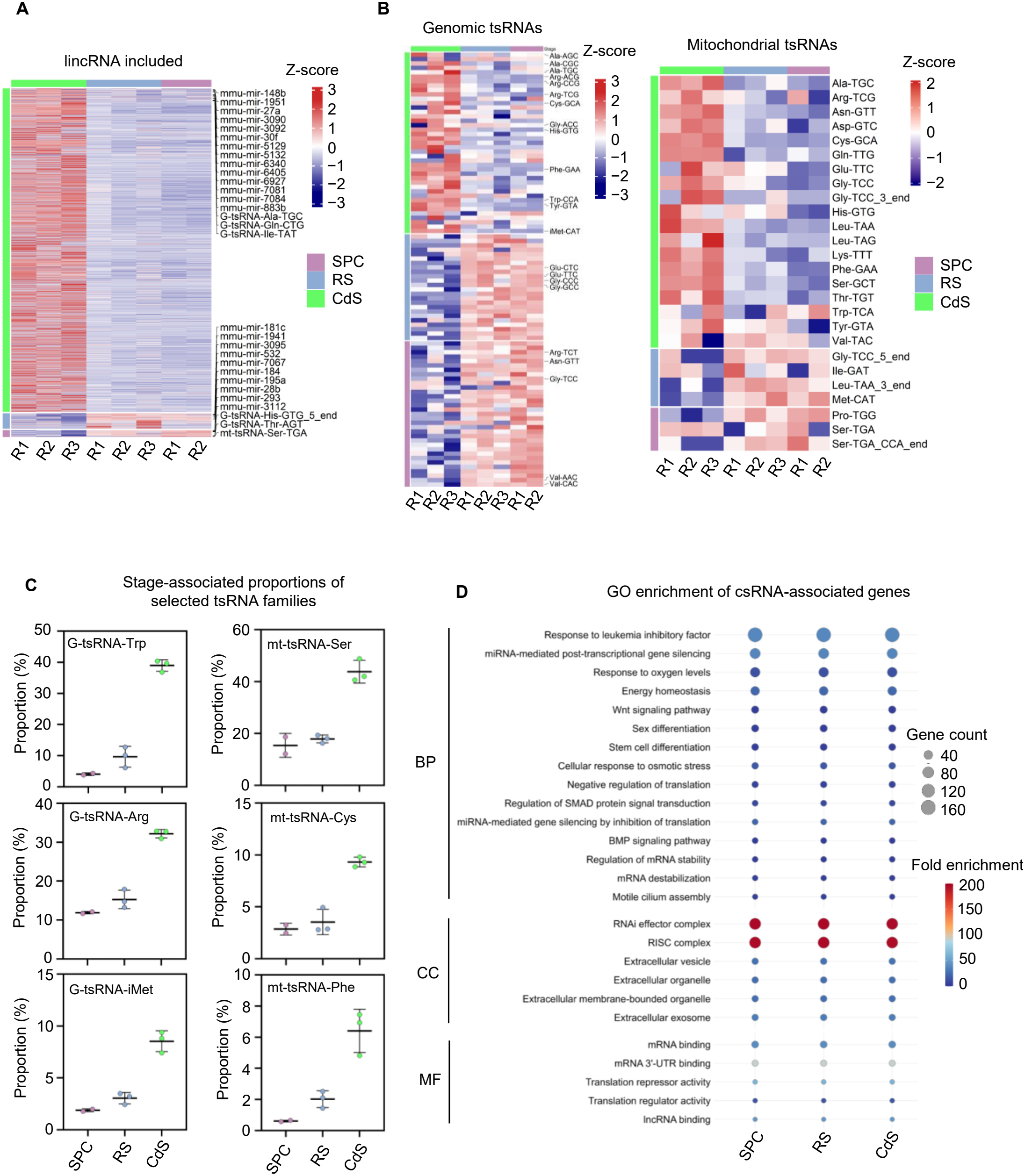
Stage-associated csRNA modules, tsRNA family dynamics, and functional enrichment across spermatogenesis. (A) Row-scaled Z-score heatmap of csRNA abundance (including lincRNAs) across biological replicates of SPC (*n* = 2), RS (*n* = 3), and CdS (*n* = 3), resolving CdS-enriched and testicular-stage-enriched modules with representative RNAs annotated. (B) Row-scaled Z-score heatmaps of G-tsRNA and mt-tsRNA family abundance across SPC, RS, and CdS replicates. (C) Proportional contribution (%) of dominant G-tsRNA and mt-tsRNA families to their respective pools across SPC, RS, and CdS. Individual replicates and mean ± SD are plotted. (D) Bubble plot of selected Gene Ontology (GO) terms enriched among csRNA-associated loci across SPC, RS, and CdS, grouped by biological process (BP), cellular component (CC), and molecular function (MF). Dot size reflects gene count; color indicates fold enrichment. See also Figure S9 and Table S6.

### AquIRE detects enzymatically sensitive RNA-associated glycan signals in testicular germ cells and cauda sperm

To test whether male germ cell and sperm RNAs carry covalently linked glycans, we employed Aqueous Identification of RNA Elements (AquIRE), in which purified total RNA is poly(A)-tailed, captured on oligo(dT) magnetic beads under denaturing conditions, and probed with biotinylated lectins and strep-Cy3(Figure 7A).^46^ Because SCLB treatment induced severe sperm head-tail dissociation^66^ and Percoll gradients alter sperm membrane lipid composition^67,68^, CdS were purified via gentle PBS washes to preserve surface integrity (Figure S10A) and lysed using heated Zymo lysis buffer supplemented with TCEP to achieve complete sperm-head disruption (Figure S10B). Denaturing agarose electrophoresis and RNA integrity number (RIN) analysis confirmed intact RNA size distributions following mock or glycosidase treatments (Figures S10C-S10F).

**Figure 7.**
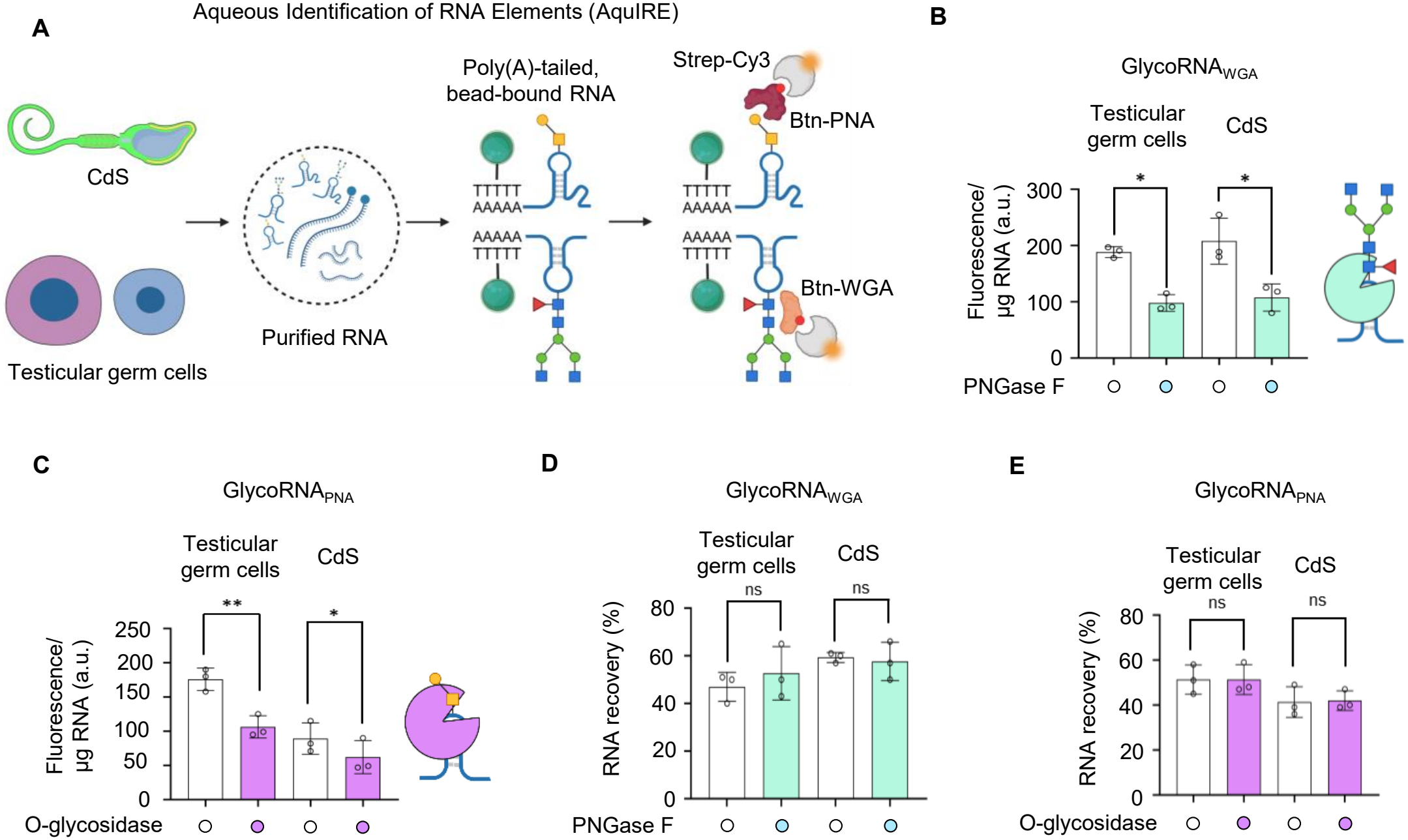
AquIRE detects PNGase F- and O-glycosidase-sensitive glycoRNA signatures in testicular germ cells and cauda sperm. (A) Schematic of the AquIRE workflow. Total RNA from testicular germ cells or CdS was poly(A)-tailed, captured on oligo(dT) magnetic beads, probed with Btn-WGA or Btn-PNA, and quantified via strep-Cy3 fluorescence. Created with BioRender.com. (B) WGA-reactive AquIRE fluorescence (normalized to *in vitro*-transcribed [IVT] RNA negative control and expressed per μg RNA, a.u.) in testicular germ cell and CdS RNA following mock treatment (−enzyme) or PNGase F digestion. (C) PNA-reactive AquIRE fluorescence in testicular germ cell and CdS RNA following mock treatment (−enzyme) or O-glycosidase digestion. (D and E) Post-assay RNA recovery (%) for WGA-AquIRE (D) and PNA-AquIRE (E) across mock- and enzyme-treated samples. Each testicular germ cell replicate was derived from one mouse; each CdS replicate was pooled from ≥4 mice. Data represent mean ± SD from three independent experiments (two-tailed paired *t*-test; ns, not significant; * *p* < 0.05; ** *p* < 0.01). See also Figure S10 and Table S7.

AquIRE detected robust WGA-reactive signals in total RNA from both testicular germ cells and CdS that were significantly reduced by PNGase F digestion (Figure 7B; Table S7), indicating PNGase F-sensitive N-glycoRNA determinants.^29^ Similarly, PNA-reactive signals were detected in both cell types and significantly attenuated by O-glycosidase digestion (Figure 7C; Table S7). Post-assay RNA recovery remained consistent (∼40%-66%) across mock and enzyme-treated samples (Figures 7D and 7E) and showed no significant correlation with fluorescence intensity for either WGA (*R*² = 0.002, *p* = 0.89; Figure 7F) or PNA (*R*² = 0.14, *p* = 0.23; Figure 7G), confirming that enzymatic signal reductions reflect glycan cleavage rather than differential RNA recovery.

### GlycanDIA MS defines stage-resolved remodeling of small RNA-associated N-glycans during spermatogenesis

To directly resolve the chemical compositions of RNA-associated N-glycans, we performed GlycanDIA high-resolution mass spectrometry^69^ on elutriated SPC and RS (>95% viability; Figure S11A) fractionated into small (<200 nt) and large (>200 nt) RNA pools (Figure 8A; Figure S11B). SDS-PAGE with Coomassie staining confirmed the absence of detectable protein carryover in purified RNA fractions (Figure S11C), ruling out glycoprotein contamination.^70,71^

**Figure 8.**
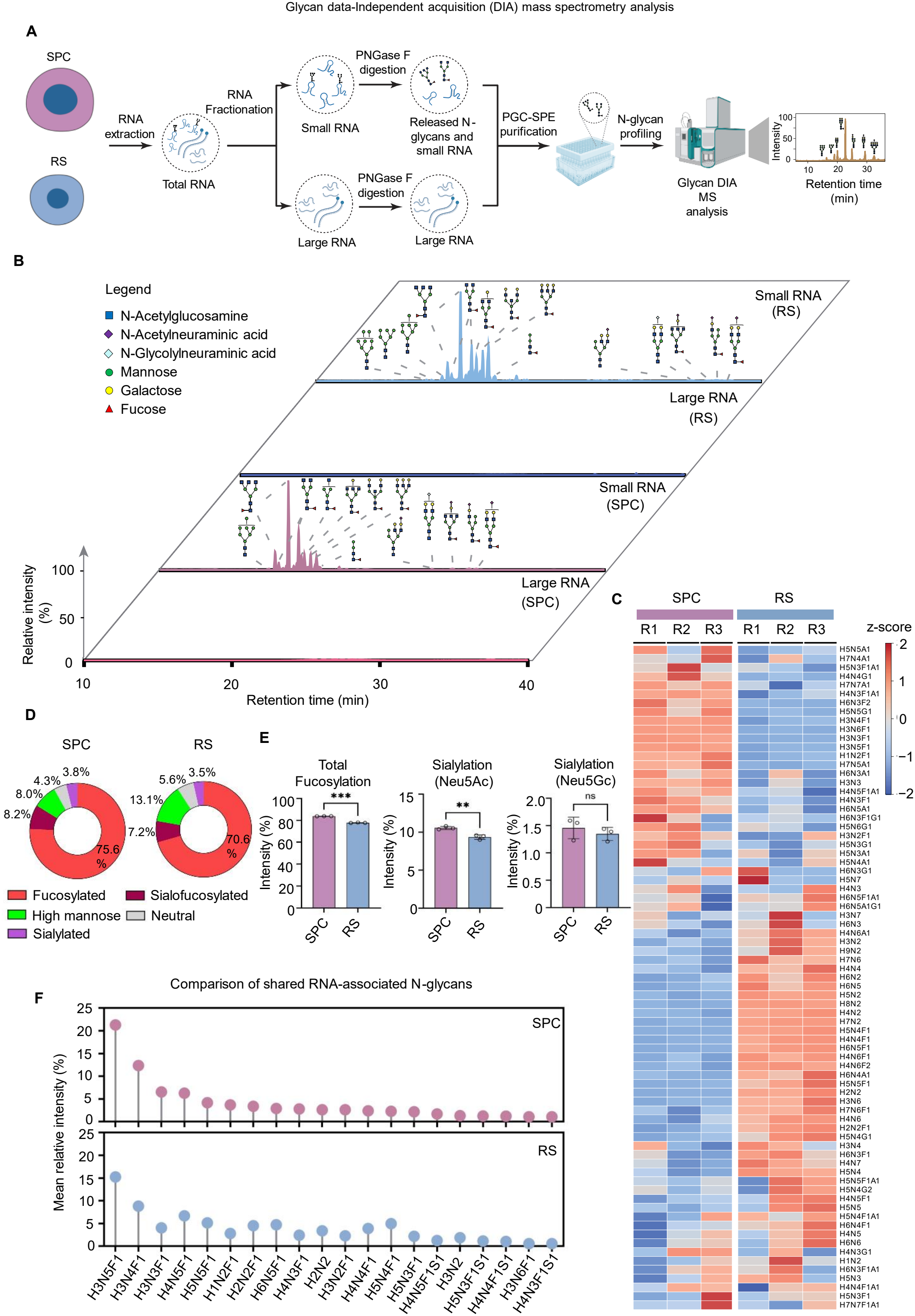
GlycanDIA MS reveals stage-resolved remodeling of small RNA-associated N-glycans between spermatocytes and round spermatids. (A) Schematic of the GlycanDIA workflow. Enzyme-purified RNA from SPC and RS was size-fractionated into small (<200 nt) and large (>200 nt) pools, digested with PNGase F, purified via porous graphitized carbon (PGC) solid-phase extraction, and analyzed by DIA-MS/MS using GlycanDIA Finder. Created with BioRender.com. (B) Representative DIA base-peak chromatograms of PNGase F-released N-glycans from small (<200 nt) and large (>200 nt) RNA fractions of SPC and RS, with representative glycans annotated in Symbol Nomenclature for Glycans (SNFG) format. (C) Row-scaled Z-score heatmap and hierarchical clustering of 75 RNA-associated N-glycan compositions quantified across SPC and RS replicates (*n* = 3). (D) Donut charts depicting the relative abundance (%) of N-glycan subtypes (fucosylated, high-mannose, sialofucosylated, neutral, and sialylated) in SPC and RS. (E) Relative abundance of total fucosylated, Neu5Ac-sialylated, and Neu5Gc-sialylated N-glycans in SPC and RS (mean ± SD, *n* = 3; two-tailed unpaired *t*-test; ns, not significant; ** *p* < 0.01; *** *p* < 0.001). (F) Lollipop plot comparing mean relative intensities of top shared small RNA-associated N-glycan compositions (H, hexose; N, *N*-acetylhexosamine; F, fucose; S, sialic acid) between SPC and RS. Each replicate was pooled from ≥5 mice (SPC) or ≥2 mice (RS). See also Figure S11 and Table S8.

DIA chromatograms revealed N-glycan signals almost exclusively in small RNA fractions (<200 nt), with distinct peak intensity distributions between SPC and RS (Figure 8B; Table S8). Hierarchical clustering of 75 quantified N-glycan compositions cleanly separated SPC and RS replicates (Figure 8C). Both stages were dominated by fucosylated N-glycans (75.6% of total relative abundance in SPC versus 70.6% in RS), whereas RS exhibited a marked expansion of high-mannose glycans (from 8.0% to 13.1%) and a modest increase in neutral glycans (from 4.3% to 5.6%), alongside minor sialofucosylated (8.2% versus 7.2%) and sialylated (3.8% versus 3.5%) fractions (Figure 8D; Table S8). Feature-level quantification confirmed a significant decrease in total fucosylation and Neu5Ac-linked sialylation in RS relative to SPC, while Neu5Gc-linked sialylation remained low and unchanged (Figure 8E). Comparison of the top 20 abundant N-glycan compositions (∼80%-83% of total signal) demonstrated that dominant SPC glycans persisted at lower relative intensities in RS while high-mannose species became more prominent (Figure 8F; Figure S11D).

### Sperm csRNAs promote macrophage association and undergo rapid remodeling during capacitation

To investigate the functional role of sperm csRNAs at cellular interfaces, we co-cultured untreated or RNase A-pretreated, eFluor 670-labeled CdS with primary female bone marrow-derived macrophages (BMDMs) at sperm-to-macrophage ratios of 1:1, 2:1, and 5:1 for 4 h (Figure 9A). Fluorescence microscopy confirmed that RNase A pretreatment did not alter eFluor 670 labeling efficiency or PNA⁺ acrosomal integrity prior to co-culture (Figure S12A). Across all ratios, RNase A pretreatment significantly reduced the number of sperm physically associated with BMDMs, phenocopying actin-dependent phagocytosis inhibition by cytochalasin D (Figures 9B and 9C; Figures S12B and S12C). Flow-cytometric quantification of eFluor 670⁺ events within CD11b⁺F4/80⁺ BMDMs confirmed a reproducible reduction in sperm-associated macrophages following RNase A pretreatment, decreasing from 50.3% to 30.3% at a 2:1 ratio and from 75.6% to 49.0% at a 5:1 ratio (Figures 9D and 9E). Notably, sperm remained predominantly surface-bound rather than internalized even after 24 h of co-culture (Figure S12E), and ELISA revealed no robust cytokine induction above the lower limit of quantification, indicating that sperm csRNAs facilitate stable intercellular association rather than acute inflammatory activation.

**Figure 9.**
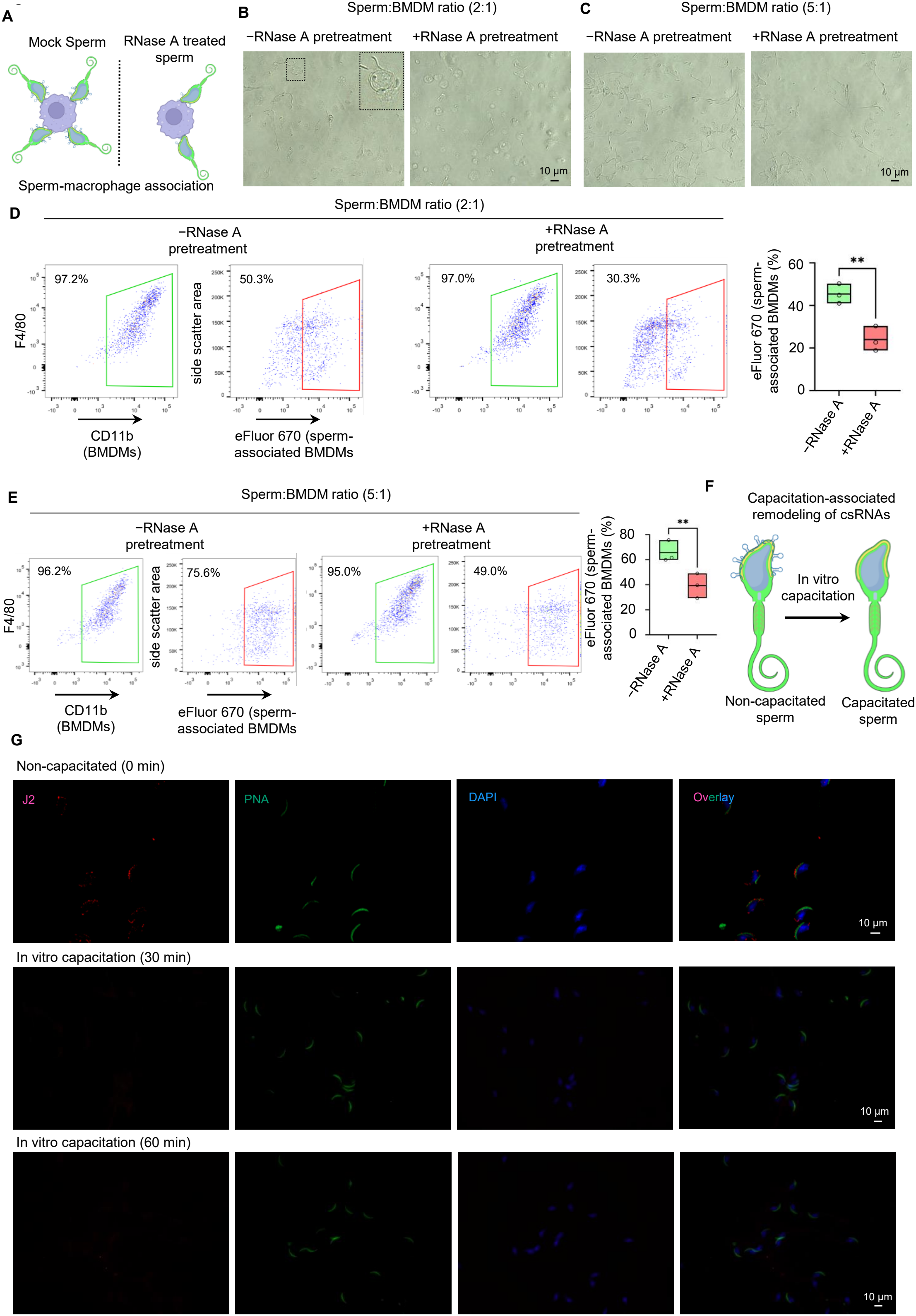
Sperm csRNAs promote macrophage association and undergo rapid remodeling during *in vitro* capacitation. (A) Schematic of the sperm-macrophage co-culture assay. Untreated (−RNase A) or RNase A-pretreated (+RNase A) eFluor 670-labeled CdS were co-cultured for 4 h with primary female bone marrow-derived macrophages (BMDMs). (B and C) Representative brightfield images of BMDMs co-cultured with untreated or RNase A-pretreated CdS at sperm-to-macrophage ratios of 2:1 (B) and 5:1 (C). Inset in (B) shows a magnified view. (D and E) Flow-cytometric gating and quantification of sperm-associated (eFluor 670⁺) CD11b⁺F4/80⁺ BMDMs at 2:1 (D) and 5:1 (E) ratios (mean ± SD, *n* = 3; two-tailed paired *t*-test; ** *p* < 0.01). (F) Schematic of live J2 csRNA profiling during *in vitro* sperm capacitation. (G) Representative live confocal images of non-capacitated CdS (0 min) and CdS incubated under capacitating conditions for 30 or 60 min, stained with J2 Ab (red), PNA (green, acrosome), and DAPI (blue). See also Figure S12.

Finally, we asked whether sperm csRNAs remodel during physiological activation by incubating CdS under *in vitro* capacitating conditions (Figure 9F). Live anti-J2 immunolabeling revealed that the prominent J2⁺ signal on non-capacitated CdS (0 min) was markedly depleted within 30 min of capacitation and remained minimal at 60 min, even under high-exposure imaging, while PNA⁺ acrosomes remained intact (Figure 9G; Figure S12D). Together, these findings demonstrate that sperm csRNAs form an interaction-competent surface layer that promotes macrophage association and is rapidly shed or remodeled during capacitation.

## Discussion

Here, we demonstrate that male germ cell differentiation and post-testicular maturation are accompanied by coordinated remodeling of cell surface RNA landscapes and RNA-associated N-glycan signatures. By integrating live anti-J2 imaging, lectin-directed proximity labeling, AMOUR-sequencing, AquIRE, GlycanDIA glycomics, and functional co-culture assays, we establish that csRNAs represent a dynamic, developmentally regulated component of the male germline surface that persists in mature sperm, promotes macrophage association, and undergoes rapid remodeling during capacitation.

### Spatial organization and glycocalyx integration of germline csRNAs

Live, non-permeabilized J2 immunolabeling revealed RNase-sensitive dsRNA-like epitopes that transition from discrete peripheral puncta on SPC and RS to a robust, head-enriched domain on CdS (Figure 1). Because J2 selectively recognizes A-form dsRNA duplexes,^37,38^ this signal likely reflects structured small RNAs, rRNA fragments, or higher-order ribonucleoprotein complexes stabilized on the sperm head during epididymal transit. Given that extracellular vesicles carry glyco-modified RNAs,^72,73^ epididymosomal transfer provides a plausible mechanism for depositing structured small RNAs onto specialized sperm head microdomains. Although exposed dsRNA is a canonical danger signal for innate immune sensors,^74^ acute RNase removal reduced rather than increased sperm–macrophage association, indicating that sperm csRNAs are spatially organized within glycocalyx microdomains to mediate controlled cell-cell contact rather than acting solely as an anti-phagocytic shield. Consistent with this organization, lectin-HRP proximity labeling with WGA, MAAII, and PNA positioned testicular germ cell csRNAs adjacent to N- and O-glycan determinants (Figure 2), echoing recent discoveries of ternary surface complexes comprising csRNAs, RBPs, and heparan sulfate.^31-33^

### Surface partitioning as a spatial dimension of sperm-borne RNA remodeling

A striking finding from AMOUR-sequencing is that CdS harbor a markedly expanded and diversified csRNA repertoire compared with SPC and RS (Figure 3), despite global transcriptional silencing and intracellular RNA depletion during spermiogenesis.^11,14,16^ Cross-dataset comparisons revealed substantial overlap between CdS csRNAs and intracellular sperm, cytoplasmic droplet (CD), and epididymosomal small RNA pools (Figure 3F and G; Figure S5E).^12,13,59^ Rather than supporting a single origin of sperm-borne RNAs, these intersections suggest that the sperm outer membrane serves as a dynamic partitioning and exchange interface reservoir, where RNAs inherited from late spermatids, shuffled via CDs, or delivered by epididymosomes are displayed prior to internalization, stabilization, or shedding. Moreover, the directional gain-and-loss trajectories of csRNAs (Figure 4B-D), together with stage-specific enrichment of 5S/12S/16S rsRNA co-abundance modules and G-tsRNA/mt-tsRNA families (such as G-tsRNA-Trp/Arg/iMet and mt-tsRNA-Ser) (Figure 5 and 6), indicate regulated surface sorting rather than passive RNA retention.

### Stage-specific remodeling of RNA-associated N-glycans

AquIRE and GlycanDIA MS confirmed that male germ cell small RNAs (<200 nt) carry enzymatically sensitive N- and O-glycan determinants. Consistent with the mouse tissue glycoRNA atlas,^69^ germ cell small RNA N-glycomes were heavily fucosylated in both SPC and RS, but progression to RS entailed selective redistribution toward high-mannose compositions and reduced Neu5Ac sialylation (Figure 7 and 8). Because carbohydrate recognition by Sertoli cell lectins is essential for germ cell survival and spermiogenesis,^21,22,75,76^ developmental tuning of RNA-associated N-glycans may modulate multivalent lectin or Siglec engagement within the seminiferous epithelium.

### An "interaction-state switch" model for sperm csRNAs during capacitation

Functionally, RNase A-mediated depletion of sperm csRNAs attenuated CdS association with primary female BMDMs without altering acrosomal integrity (Figure 9), paralleling observations in neutrophils and extracellular vesicles where surface RNAs and glycoRNAs promote multivalent adhesion and cellular uptake.^33,34,73,77,78^ Notably, *in vitro* capacitation triggered rapid depletion of J2-reactive sperm csRNAs within 30 min (Figure 9), coinciding with classical capacitation-associated surface reprogramming such as deciduous sialylation and SPINK3 shedding.^25,79,80^ We propose an "interaction-state switch" model: cauda sperm maintain a csRNA-rich, interaction-competent surface during epididymal storage, whereas capacitation-induced shedding of csRNAs weakens multivalent contacts with female reproductive tract macrophages, helping selected sperm evade immune sequestration as they acquire hyperactivated motility and fertilization competence.^26,27,81^ Future work identifying the specific csRNA species, RBP/heparan sulfate anchors, and SIDT-dependent trafficking pathways^34^ in mouse and human sperm will further elucidate how surface RNA dynamics govern mammalian fertility and paternal epigenetic inheritance.

### Limitations of the study

Several technical constraints warrant consideration. First, progressive chromatin compaction during spermiogenesis yields low total RNA in mature sperm, requiring pooled multi-animal inputs for sperm AquIRE assays and currently precluding GlycanDIA MS profiling of CdS N-glycans. Second, enzymatic dissociation of seminiferous tubules at 37°C to isolate SPC and RS, although minimized using brief TrypLE digestion, may induce partial membrane recycling or loss of weakly tethered csRNAs; future *in situ* tubular labeling or cold-adapted workflows will refine quantitative baselines. Third, while GlycanDIA resolved N-glycan compositions, low germline RNA yields precluded MS profiling of O-glycoRNAs due to the lack of a universal O-glycanase.^82^ Finally, metabolic glycan labeling is constrained in primary germ cells by the blood-testis barrier,^83^ so direct single-molecule visualization of surface-displayed glycoRNAs (e.g., via ARPLA^84^) remains an important goal for future studies.

## Methods

### Mice

Wild-type adult male and female C57BL/6J mice (10-12 weeks old) were maintained in a temperature- and humidity-controlled, specific-pathogen-free facility under a 12 h light/12 h dark cycle with *ad libitum* access to food and water. All animal care and experimental procedures were approved by the Animal Research Committee of the University of Science and Technology of China (approval no. 2019 N(A)-299; J.Q.B.).

### Cell lines

HeLa cells were maintained under standard culture conditions and used as positive controls for lectin-directed proximity labeling validation.

## Method Details

### RNase-free practices

All procedures were conducted under stringent RNase-free conditions using nuclease-free water, RNase-free buffers, and certified RNase-free plasticware. Workspaces, surgical instruments, and equipment were decontaminated with RA-10 denuclease reagent (Sangon Biotech, Cat# A510339) before use, and samples were maintained on ice whenever feasible.

### Isolation of testicular germ cells and cauda sperm

Immature testicular germ cells, spermatocytes (SPC), and round spermatids (RS) were isolated and purified by centrifugal elutriation following our optimized STAR protocol^85^ with modifications to preserve surface RNAs. During seminiferous tubule dissociation, TrypLE (Gibco, Cat# 12604021) was substituted for trypsin and applied for 5 min at 37°C with shaking at 80 rpm to minimize csRNA disruption and vesicular trafficking. Cells were pelleted at 500 × *g* for 5 min at 4°C, assessed for viability (>95% by trypan blue exclusion), and processed immediately.

Cauda sperm (CdS) were isolated as described^12^ with minor modifications. Excised cauda epididymides were rinsed in RNase-free 1× PBS (Sangon Biotech, Cat# B540627-0500), dissected free of adipose and vascular tissues under a stereomicroscope, transferred to fresh PBS, and incised at avascular sites to release luminal sperm. Sperm were allowed to disperse for 15 min at 37°C, gently homogenized using a wide-bore P1000 tip, and washed twice in 1× PBS rather than somatic cell lysis buffer (SCLB) to avoid head-tail dissociation.

### Quality control of testicular germ cells and cauda sperm

Germ cell viability was monitored throughout live-labeling workflows (0-120 min) via trypan blue staining. CdS motility was scored by brightfield microscopy, and vitality was determined using Eosin-Nigrosin staining (Anhui Anke Biotechnology Group) mixed 1:1 (v/v) for 30 s at room temperature. Acrosomal integrity was evaluated both by immunofluorescence using Alexa Fluor 488-conjugated PNA lectin (2 μg/mL, 1:500; Invitrogen, Cat# L21409) on 4% paraformaldehyde (PFA)-fixed smears and by the hypo-osmotic swelling (HOS) test coupled with Coomassie Brilliant Blue R-250 staining (Solarbio, Cat# C8430).^41,42^

### Live anti-J2 immunolabeling of csRNAs

Freshly isolated testicular germ cells and CdS (2 × 10⁶ cells per 500 μL) were blocked in ice-cold FACS buffer (0.5% BSA in 1× PBS) for 30 min on ice. For RNase digestion controls, cells were incubated with 100 μg/mL RNase A (NEB, Cat# T3018L) for 10 min at 37°C with gentle inversion every 2 min; for inhibitor controls, 1 μg RNase A was pre-incubated with 10 μL RNase inhibitor (40 U/μL; APExBIO, Cat# K1046) for 30 min at 25°C prior to addition. Cells were washed once (300-350 × *g*, 4 min, 4°C), incubated with 10 μg/mL mouse anti-dsRNA J2 antibody (Scicons, Cat# RNT-SCI-10010200) in 100 μL FACS buffer for 30 min on ice, washed, and stained with Alexa Fluor 647-conjugated goat anti-mouse IgG (1:100; Beyotime, Cat# A0473) for 30 min on ice in the dark. After washing, cells were fixed in 4% PFA for 30 min at 25°C in the dark. For flow cytometry (analyzed in FlowJo), CdS were counterstained with PNA (2 μg/mL) for 2 h at 25°C. For confocal microscopy, fixed cells were spread onto glass slides, stained with PNA overnight at 4°C (for CdS) and DAPI, and mounted in antifade medium (Beyotime, Cat# P0128S).

### Lectin-directed proximity labeling and blotting

Biotinylated WGA (Vector Labs, Cat# B-1025-5), MAAII (Vector Labs, Cat# B-1265-1), or PNA (Vector Labs, Cat# B-1075-5) (5 μg/mL final) was pre-complexed with strep-HRP (8 μg/mL final; Beyotime, Cat# A0303) for 45 min at room temperature in lectin blocking buffer (0.5% BSA, 20 mM HEPES, 150 mM NaCl, 1 mM MgCl₂, 1 mM MnCl₂, 1 mM CaCl₂). Viable testicular germ cells (20-30 × 10⁶ cells, >95% viability) or HeLa cells were blocked for 15 min at 4°C, incubated with lectin-HRP complexes for 45 min at 4°C with gentle agitation, and washed twice with ice-cold 1× PBS (400 × *g*, 5 min, 4°C). Cells were resuspended in 350 μM Btn-aniline (Iris Biotech, Cat# LS-3970) in 1× PBS for 1 min on ice, followed by addition of 1 mM H₂O₂ for 2 min at room temperature, and quenched immediately with 5 mM Trolox and 10 mM sodium ascorbate in 1× PBS. Omission of Btn-aniline or H₂O₂ served as negative controls.

For immunofluorescence, PFA-fixed cells on slides were permeabilized with 0.2% Triton X-100 for 10 min, stained with 1 μg/mL strep-Cy3 (APExBIO, Cat# K1079) for 30 min, and counterstained with DAPI (2 μg/mL; Thermo Fisher Scientific, Cat# 62248). For RNA blotting, total RNA was extracted with pre-warmed TRIzol (Sangon Biotech, Cat# B511311-0500) at 37°C for 15-20 min, treated with proteinase K,^34^ and optionally digested with 15 U micrococcal nuclease (MNase; NEB, Cat# M0247S) in 5 mM CaCl₂ for 1 h at 37°C prior to purification with an RNA Clean & Concentrator-5 kit (Zymo Research, Cat# R1013). For semi-dry northern blotting,^84^ 40 μg RNA was resolved on a denaturing agarose gel, equilibrated in 0.5× TBE, and transferred onto a 0.45 μm nitrocellulose membrane (Cytiva, Cat# 10600002) at 20 V for 30-40 min at 4°C. For dot blotting,^49^ 10-20 μg RNA was spotted onto a pre-activated 0.45 μm PVDF membrane (Immobilon-P, Cat# IPVH00010). Membranes were UV-C crosslinked (0.18 J/cm²), blocked in protein-free blocking buffer (BOSTER, Cat# AR0041), incubated overnight at 4°C with strep-HRP (1:1000), and imaged with ECL substrate.

### AMOUR-sequencing and bioinformatics analysis

SPC (*n* = 2), RS (*n* = 3), and CdS (*n* = 3) with >95% viability were fixed without permeabilization in 4% PFA for 15 min at 25°C, washed twice in 1% BSA/PBS, and processed by AMOUR.^51^ Briefly, 1 × 10⁶ cells per replicate were captured on concanavalin A magnetic beads (Bangs Laboratories, Cat# BP531), washed in PBS containing 1 mM ATP and 0.2 U/μL RNase inhibitor (Vazyme, Cat# R301-01), annealed with 0.25 μM T7N9 primer (37°C for 5 min, then 25°C for 5 min), and linearly amplified with T7 RNA polymerase (Thermo Fisher Scientific, Cat# EP0112) for 2 h at 37°C. Amplified RNA was purified using Dynabeads MyOne Silane (Thermo Fisher Scientific, Cat# 37002D), and sequencing libraries were constructed using the m⁶A-SAC-seq adapter-ligation strategy (oligonucleotides listed in Table S1).^86,87^

Adapter-trimmed reads (Cutadapt; 15-45 nt) were aligned to the mouse genome (GRCm38/mm10) and annotated via SPORTS^52^ (≤3 mismatches) against miRBase, rRNAdb, GtRNAdb, and piRBase. RNAs detected across all replicates of a stage (RPM ≥ 5 in ≥1 replicate) were retained. Differential abundance was evaluated in edgeR using TMM normalization and quasi-likelihood *F*-tests (*p* < 0.05, |log₂FC| > 2).^88^ PCA (prcomp), correlation matrices (ComplexHeatmap), Z-score heatmaps (pheatmap), and GO enrichment (clusterProfiler)^89^ were performed in R.

### AquIRE glycoRNA detection

Total RNA was isolated using the Quick-RNA Miniprep Kit (Zymo Research, Cat# R1054) with in-column DNase I digestion. Testicular germ cells (10 × 10⁶) were lysed at 37°C for 10-15 min, whereas CdS (10 × 10⁶) were homogenized at 60°C (1,000 rpm, 10 min) followed by addition of 100 mM TCEP (Sangon Biotech, Cat# A600974-0005) for complete head lysis.^90^ For glycosidase controls, 5 μg RNA was incubated with 2 μL PNGase F (500,000 U/mL; NEB, Cat# P0704S) or 2 μL O-glycosidase (50,000 U/mL; NEB, Cat# P0733S) in 1× GlycoBuffer 2 for 2 h at 37°C and column-purified.

For AquIRE,^46^ 2 μg germ cell RNA, 1 μg CdS RNA, or *in vitro*-transcribed (IVT) negative control RNA (HiScribe T7 Kit; NEB, Cat# E2040S) was poly(A)-tailed using *E. coli* poly(A) polymerase (NEB, Cat# M0276), denatured at 65°C for 5 min in oligo(dT) denaturing buffer (2% SDS, 20 mM Tris-HCl pH 7.5, 200 mM NaCl), chilled on ice, and captured on oligo(dT) magnetic beads (10 μL/μg RNA; APExBIO, Cat# K1306). Bead-bound RNA was incubated with biotinylated WGA or PNA (1:200) for 1.5 h and strep-Cy3 (1:200) for 1 h in IP wash buffer (20 mM Tris-HCl pH 7.5, 200 mM NaCl, 1 mM EDTA) containing RNase inhibitor, eluted in 200 μL nuclease-free water, and measured on a Synergy H1 plate reader (Ex 540 nm / Em 580 nm; Table S2). Background-subtracted fluorescence (IVT set to 0) was normalized per μg input RNA, and RNA recovery (%) was quantified on a NanoPhotometer N50 (Implen).

### GlycanDIA N-glycomics of spermatocyte and round spermatid RNAs

Elutriated SPC (pooled from ≥5 mice/replicate) and RS (≥2 mice/replicate) were lysed in RNAzol RT (Sigma, Cat# R4533) at 50°C for 15 min, phase-separated, isopropanol-precipitated, treated with proteinase K and mucinase, and fractionated into small (<200 nt) and large (>200 nt) RNA pools.^69^ RNA integrity and absence of protein carryover were verified by 1% agarose-formaldehyde denaturing electrophoresis, Qsep100 capillary electrophoresis, and Coomassie-stained SDS-PAGE.^70^ Purified RNA fractions in 100 mM HEPES were denatured at 100°C for 2 min and digested overnight at 37°C with PNGase F (4 μL, 500,000 U/mL). Released N-glycans were enriched on Hypercarb SPE 96-well plates (Thermo Fisher Scientific, Cat# 60302-607), dried, and analyzed on a Waters nanoAcquity UPLC M-Class system coupled to a SCIEX ZenoTOF 8600 mass spectrometer (Hypercarb PGC column, 1 × 100 mm, 3 μm; zenoSWATH positive mode, MS1 *m/z* 500-2000, MS2 *m/z* 140-1800).^69^ Data were processed using GlycanDIA Finder, Skyline, and GlycoNote.^91^

### Sperm-macrophage association and *in vitro* capacitation assays

Primary bone marrow-derived macrophages (BMDMs) were differentiated from 6-week-old female C57BL/6J mice. Bone marrow cells were flushed from the femurs and tibiae, subjected to erythrocyte lysis, washed, and cultured in DMEM containing 10% FBS, 1% penicillin-streptomycin, and 20 ng/mL M-CSF for 4-5 days.^92^ Following differentiation, adherent BMDMs were collected and seeded for co-culture assays. Untreated or RNase A-pretreated (100 μg/mL, 10 min, 37°C) CdS were washed in PBS, labeled with 2.5 μM Cell Proliferation Dye eFluor 670 (Invitrogen, Cat# 65-0840-85) for 10 min at room temperature,^93^ and co-cultured with BMDMs at 1:1, 2:1, or 5:1 sperm-to-BMDM ratios in Opti-MEM (Gibco, Cat# 31985070) for 4 h (or 24 h) at 37°C, 5% CO₂. Parallel BMDMs were pretreated with 1 μM cytochalasin D (Gibco, Cat# PHZ1063) for 1 h as a phagocytosis-inhibition control. After washing away unbound sperm, BMDMs were stained for CD11b and F4/80 and analyzed by flow cytometry for eFluor 670⁺ BMDMs, while supernatants were assayed for cytokines by ELISA.

For *in vitro* capacitation, freshly isolated CdS were incubated in TYH medium at 37°C, 5% CO₂ for 0, 30, or 60 min, immediately subjected to live anti-J2 immunolabeling with PNA and DAPI counterstaining, and imaged on a Zeiss LSM880 Airyscan confocal microscope using 63× and 100× oil-immersion objectives. Fluorescence intensities were quantified in ImageJ (Fiji).

## Quantification and Statistical Analysis

Statistical analyses were performed using GraphPad Prism 10 and R. Data are presented as mean ± SD unless otherwise indicated. Two-group comparisons were evaluated using two-tailed paired or unpaired Student’s *t*-tests, and multi-group comparisons were analyzed using one-way or two-way ANOVA with appropriate multiple-comparison corrections. Non-parametric sequencing abundance distributions and module enrichments were evaluated using two-sided Wilcoxon rank-sum tests and Fisher’s exact tests, respectively. Sample sizes (*n*) and exact *p*-value thresholds are reported in the figure legends.

## Data and Code Availability

- Raw AMOUR-sequencing data have been deposited at the NCBI Sequence Read Archive (SRA) under BioProject accession number PRJNA1513778.
- Raw GlycanDIA mass spectrometry data have been deposited at MassIVE under accession code MSV000101898.

## Acknowledgments

We thank Hai-Hong Zha, Hanpeng Jiang, Chenchun Zhong, and Zhimin Long (SCIEX, Analytical Instrument Trading Co., Ltd., Shanghai, China) for assistance with mass spectrometry analysis, and Sohail Khan and Ahitsham Umar (from the Institute of Immunology, University of Science and Technology of China) for expert advice on figure preparation, and John R.P. Knight (University of Manchester, United Kingdom), Ryan A. Flynn (Boston Children’s Hospital and Harvard Medical School, USA), and Colin C. Conine (University of Pennsylvania and Children’s Hospital of Philadelphia, USA) for insightful suggestions regarding glycoRNA biology, cell surface RNAs, and sperm RNA biology.

## Author Contributions

Conceptualization, J.B.; Methodology, J.B., M.N., Y.X., and L.H.; Investigation, M.N., X.J., W.Y., and J.J.Y.; Formal Analysis, X.F., C.X., M.N., and W.L.; Resources, J.W., I.U., J.Z., Y.Z., Z.S., Q.H., and X.X.; Writing – Original Draft, M.N.; Writing – Review & Editing, J.B., Y.X., L.H., and X.Q.; Visualization, M.N., X.F., I.U., and J.J.Y.; Supervision, J.B., L.H., Y.X., and X.Q.

## Declaration of generative AI technologies in the writing process

During the preparation of this manuscript, the authors used generative AI to improve the readability and clarity of the text. The authors subsequently reviewed, verified, and revised all AI-assisted text as necessary.

