## Supplementary Information for "Stage-resolved remodeling of cell surface RNAs and RNA-associated N-glycans shape sperm maturation and macrophage interaction"

### Supplementary Figure S1

Quality-control assessment for live csRNA labeling

**A** Vitality
(Eosin-Nigrosin)

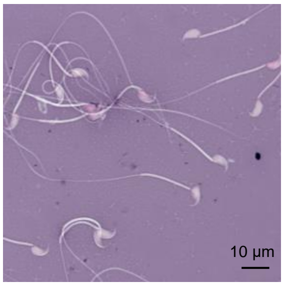


**B** Acrosome
(HOS +Coomassie)

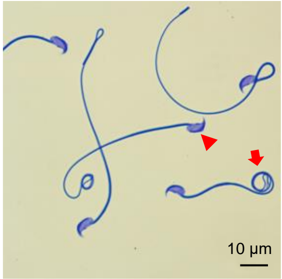


**C** Acrosome
(PNA)

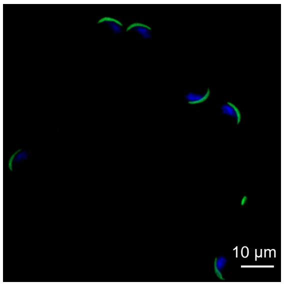


**D**

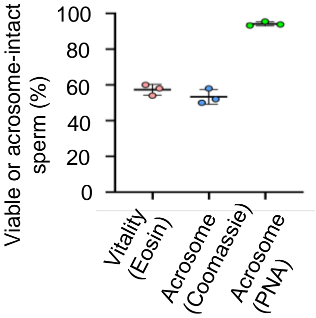


**E** Testicular germ cells viability (Trypan blue staining)

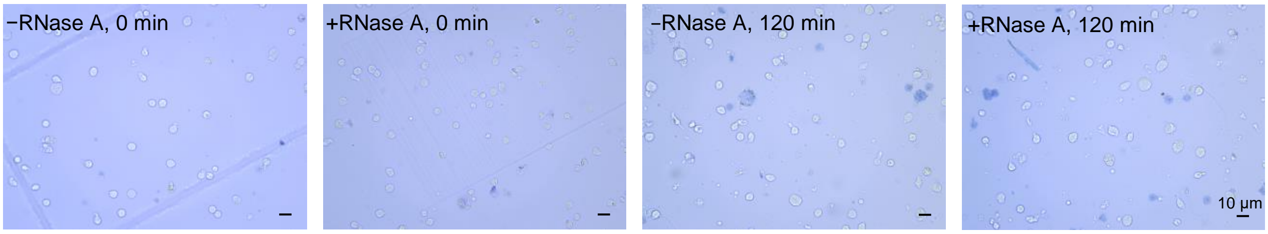


**F**

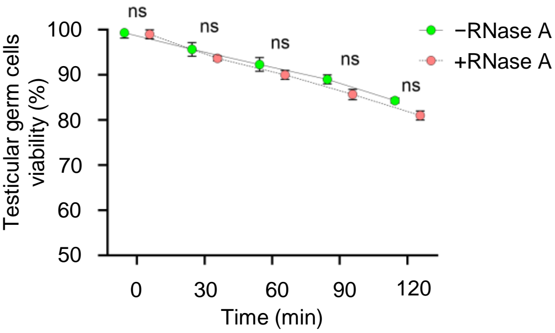

### Supplementary Figure S2

**A**

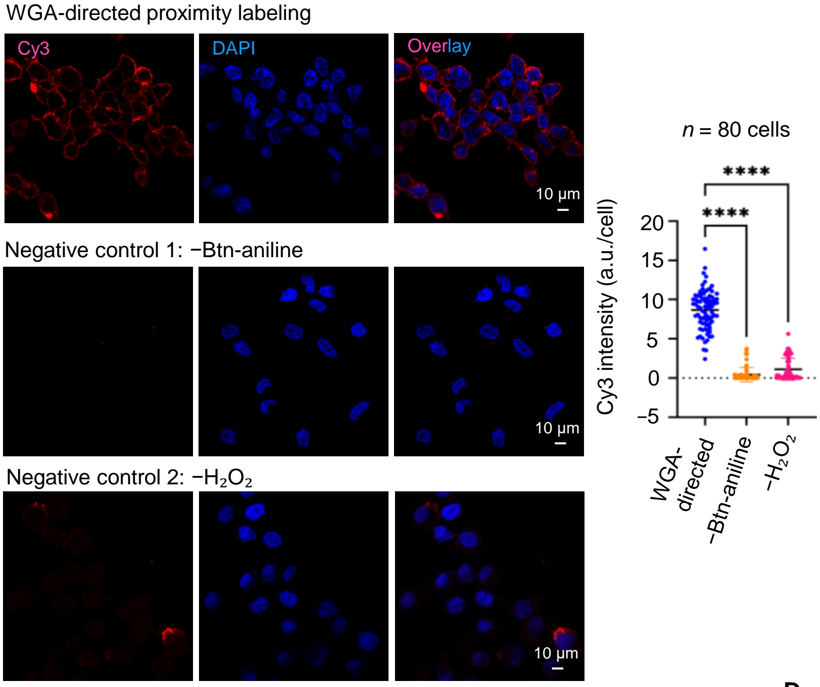


**B**

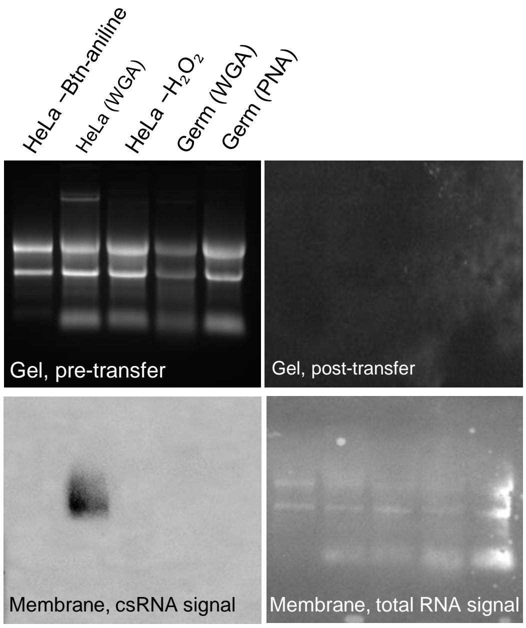


**C**

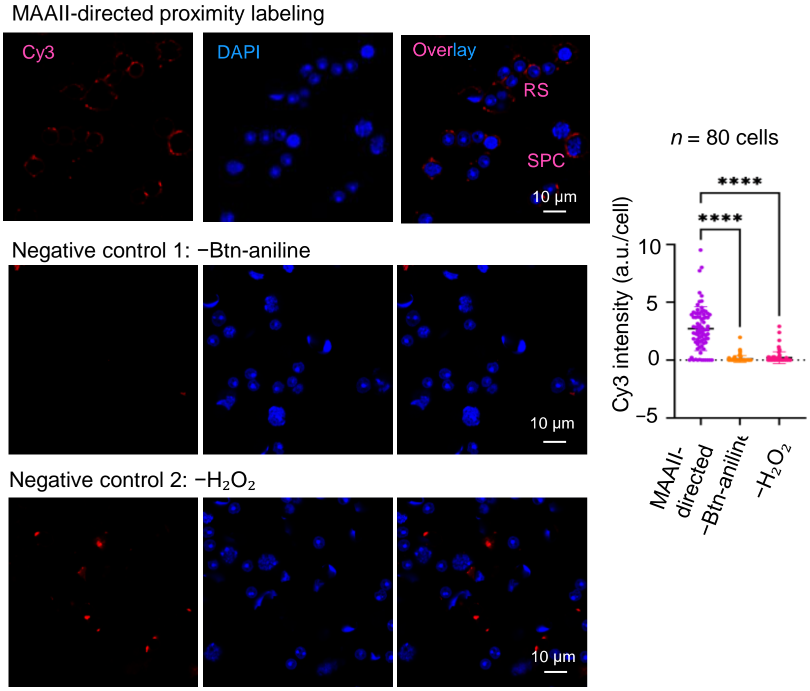


**D**

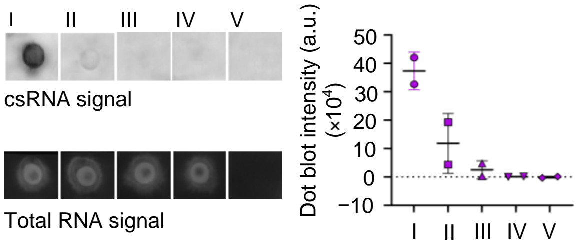

### Supplementary Figure S3

**A**

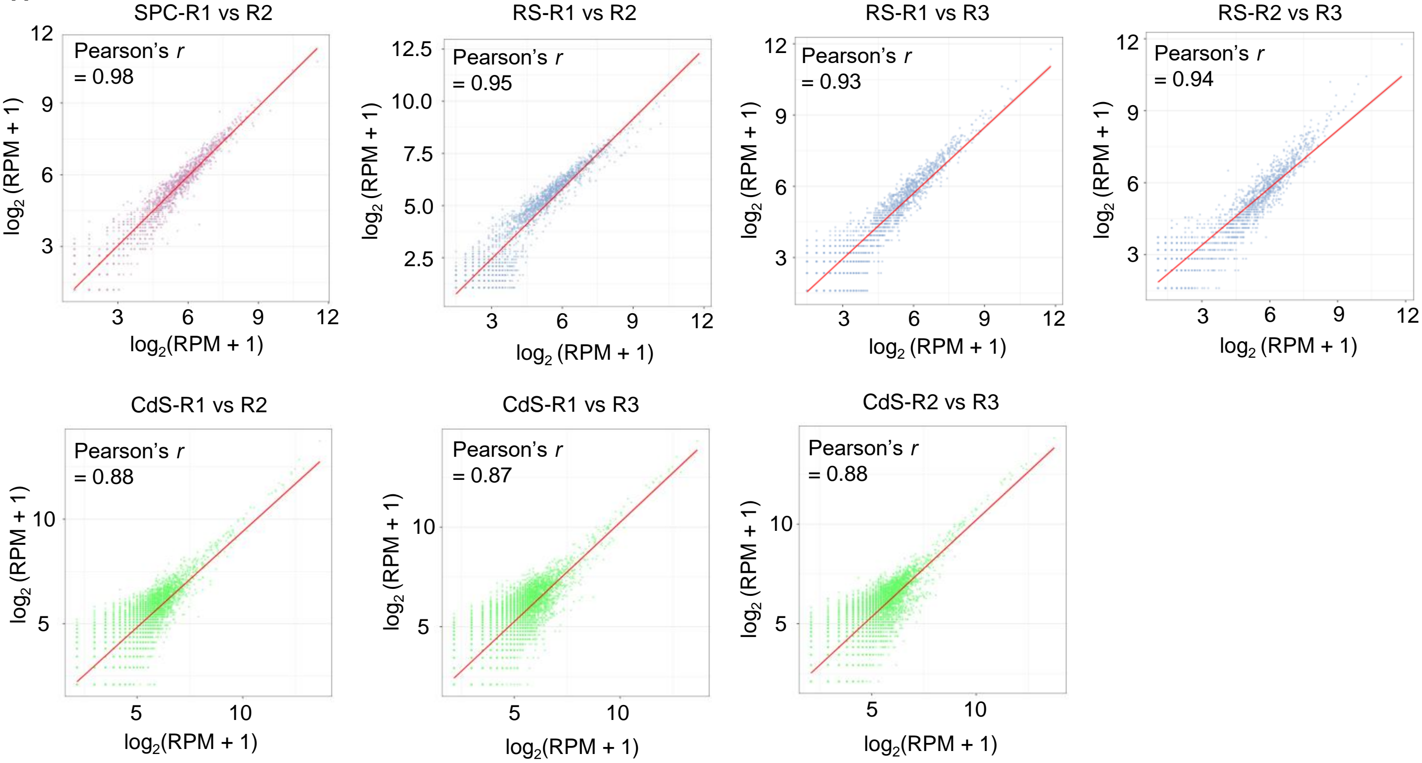



**B**

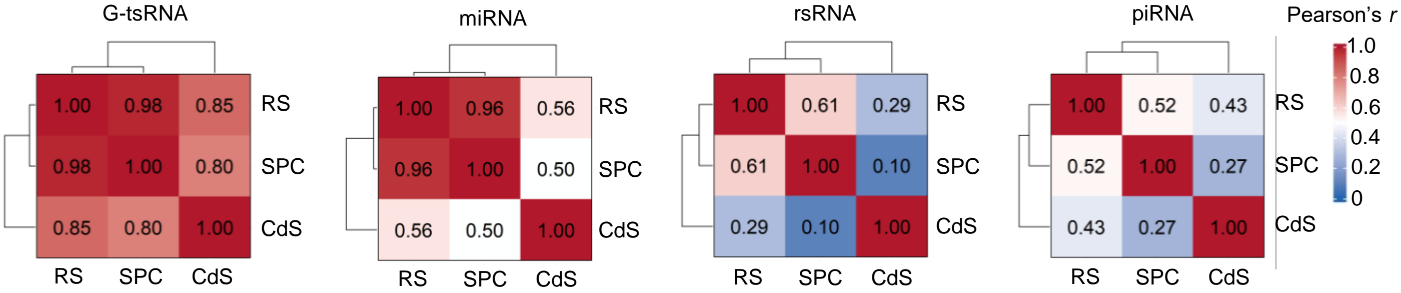

### Supplementary Figure S4

SPORTS-resolved abundance and size-distribution of RNAs

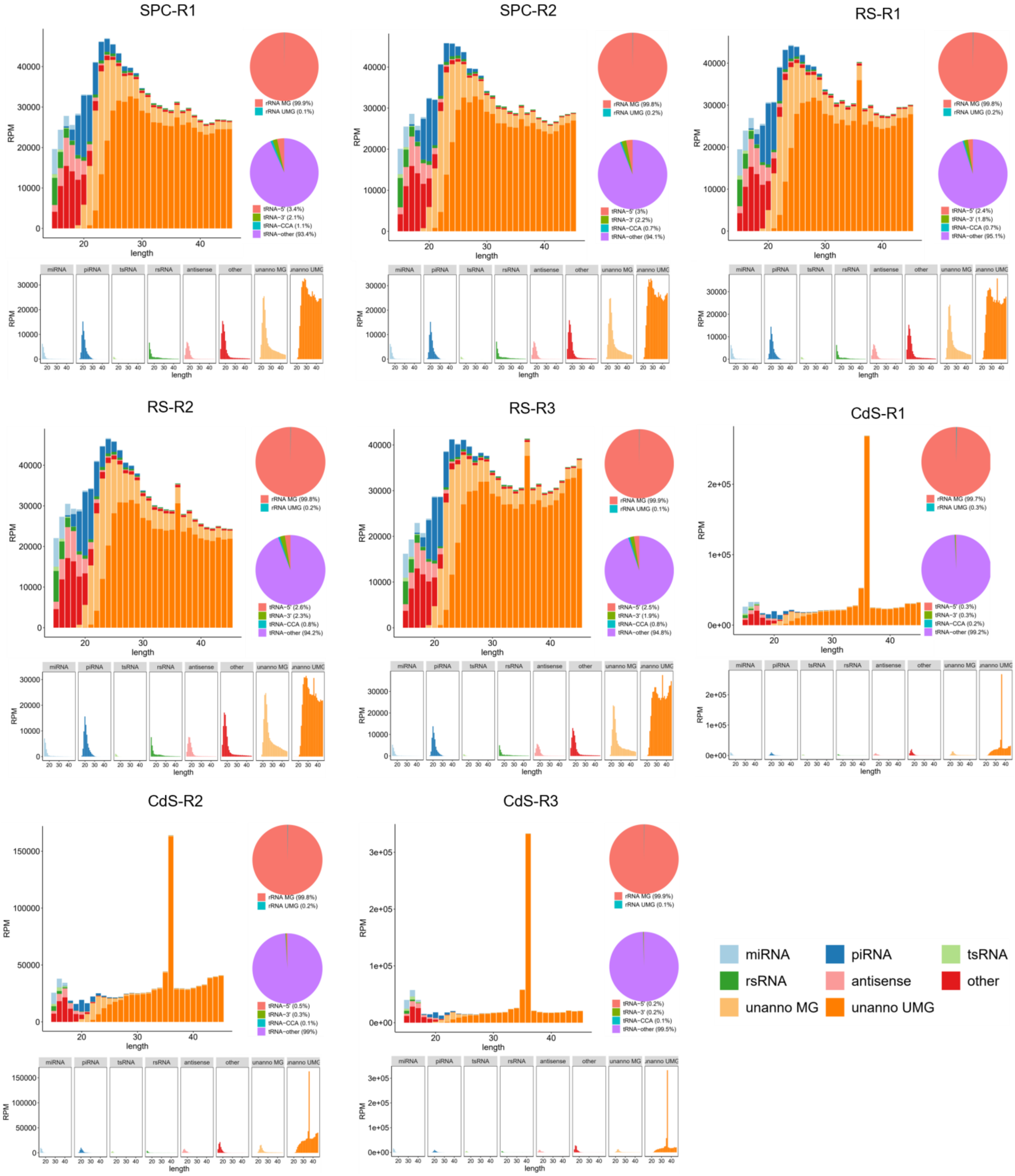

### Supplementary Figure S4 (Continued)

SPORTS-resolved abundance and size-distribution of RNAs

SCLB-treated CdS-R1
(Wang et al. 2023)

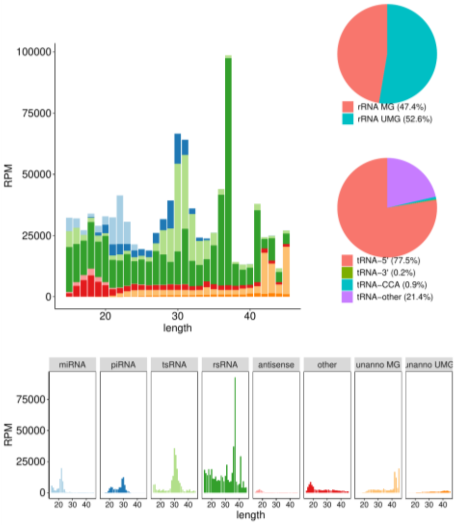


SCLB-treated CdS-R2
(Wang et al. 2023)

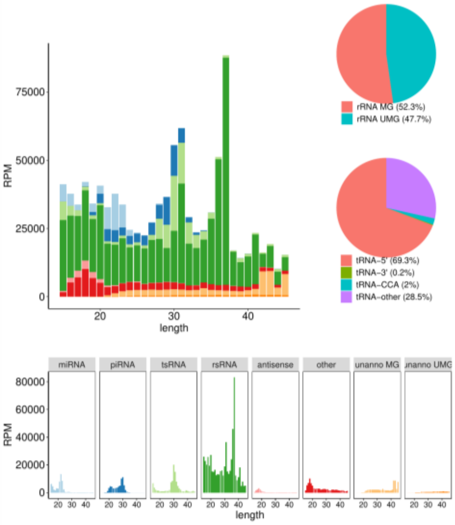


CdS CD-R1
(Wang et al. 2023)

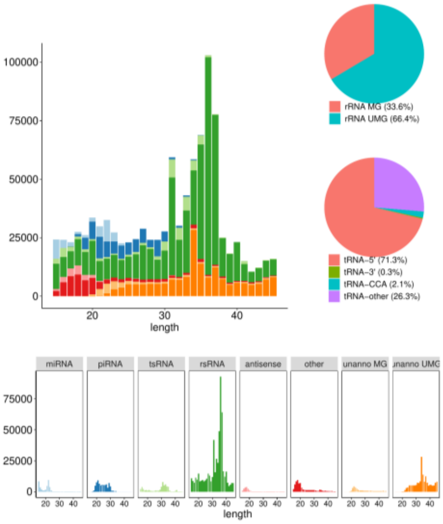


CdS CD-R2
(Wang et al. 2023)

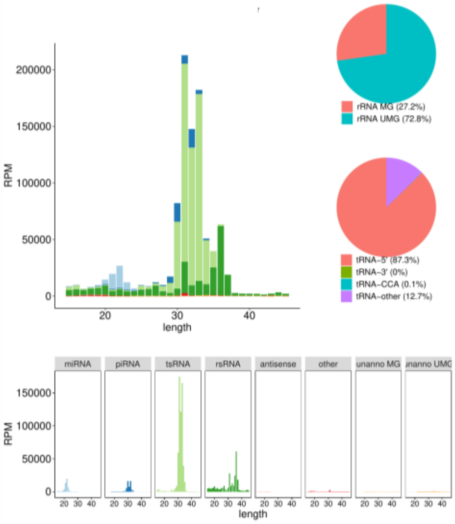


CdS CD-R3
(Wang et al. 2023)

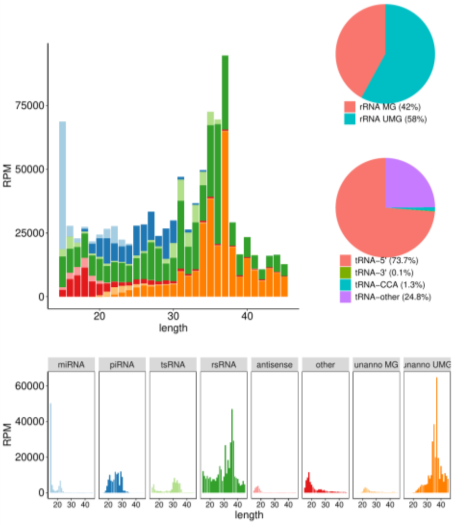


CdS epididymosome-R1
(Sharma et al. 2018)

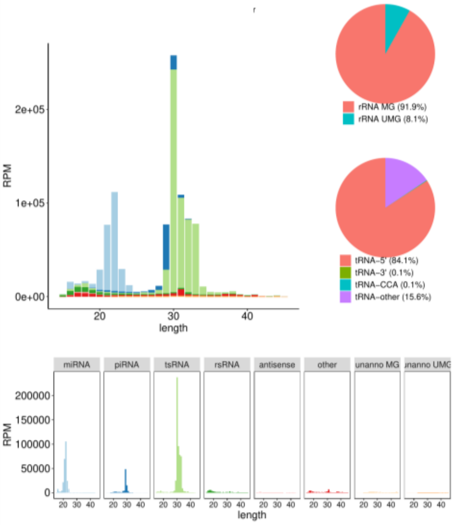


CdS epididymosome-R2
(Sharma et al. 2018)

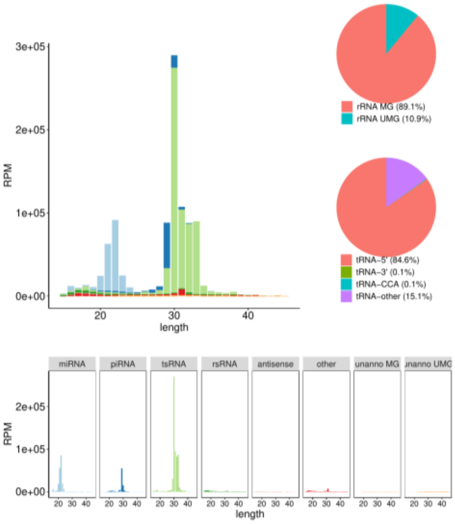


CdS epididymosome-R3
(Sharma et al. 2018)

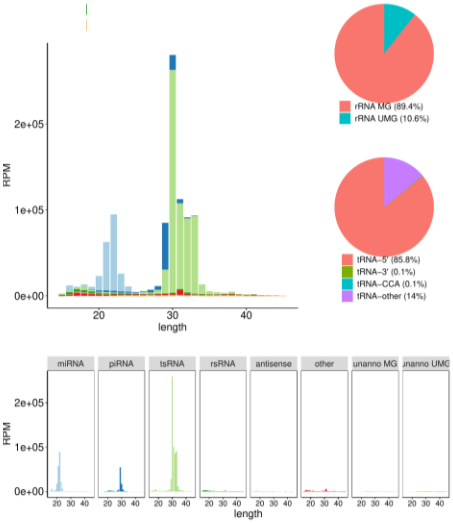


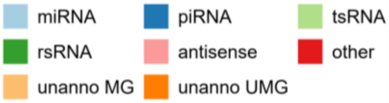

### Supplementary Figure S5

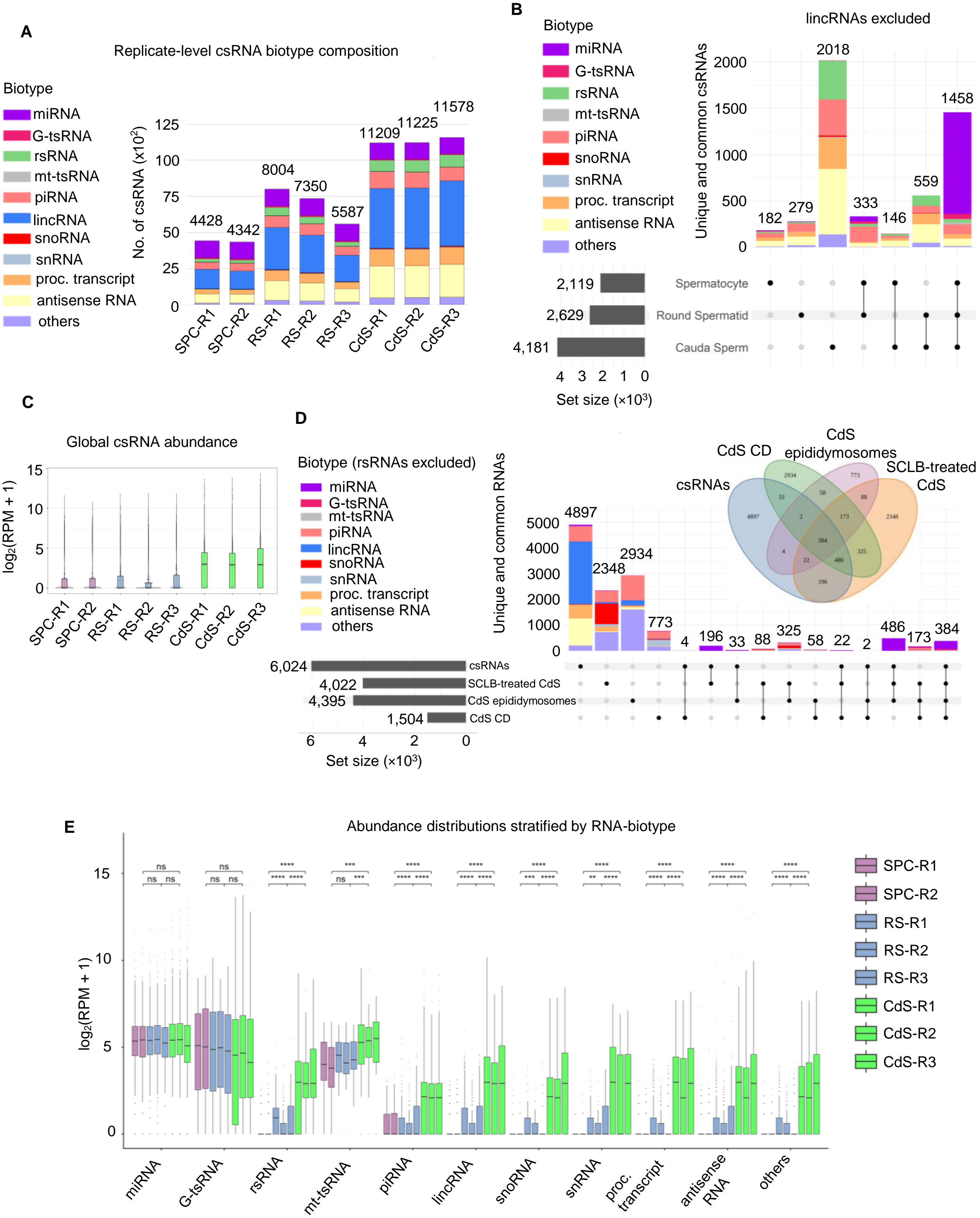

### Supplementary Figure S6

Stage-wise gain and loss of csRNAs

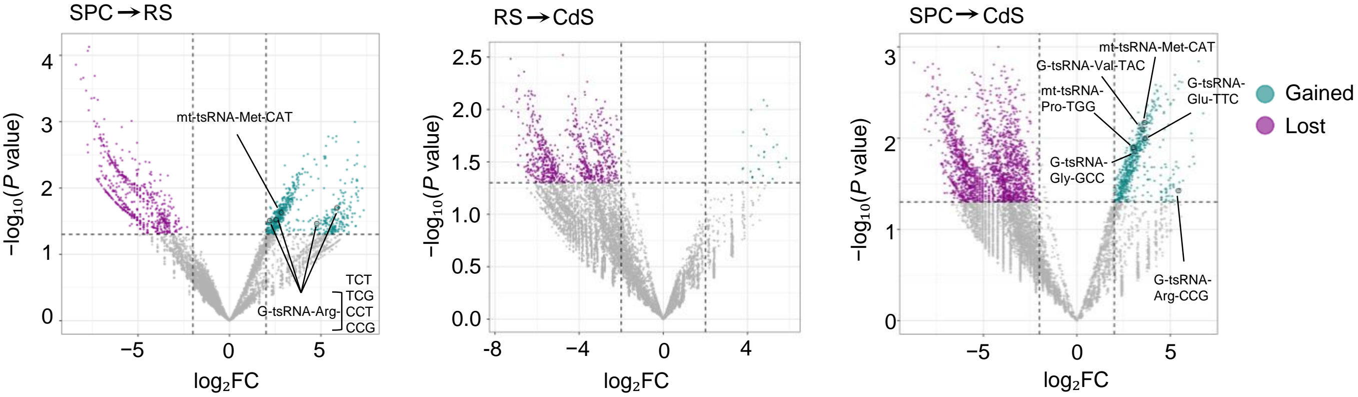

### Supplementary Figure S7

**A** Mapping profiles of rsRNAs

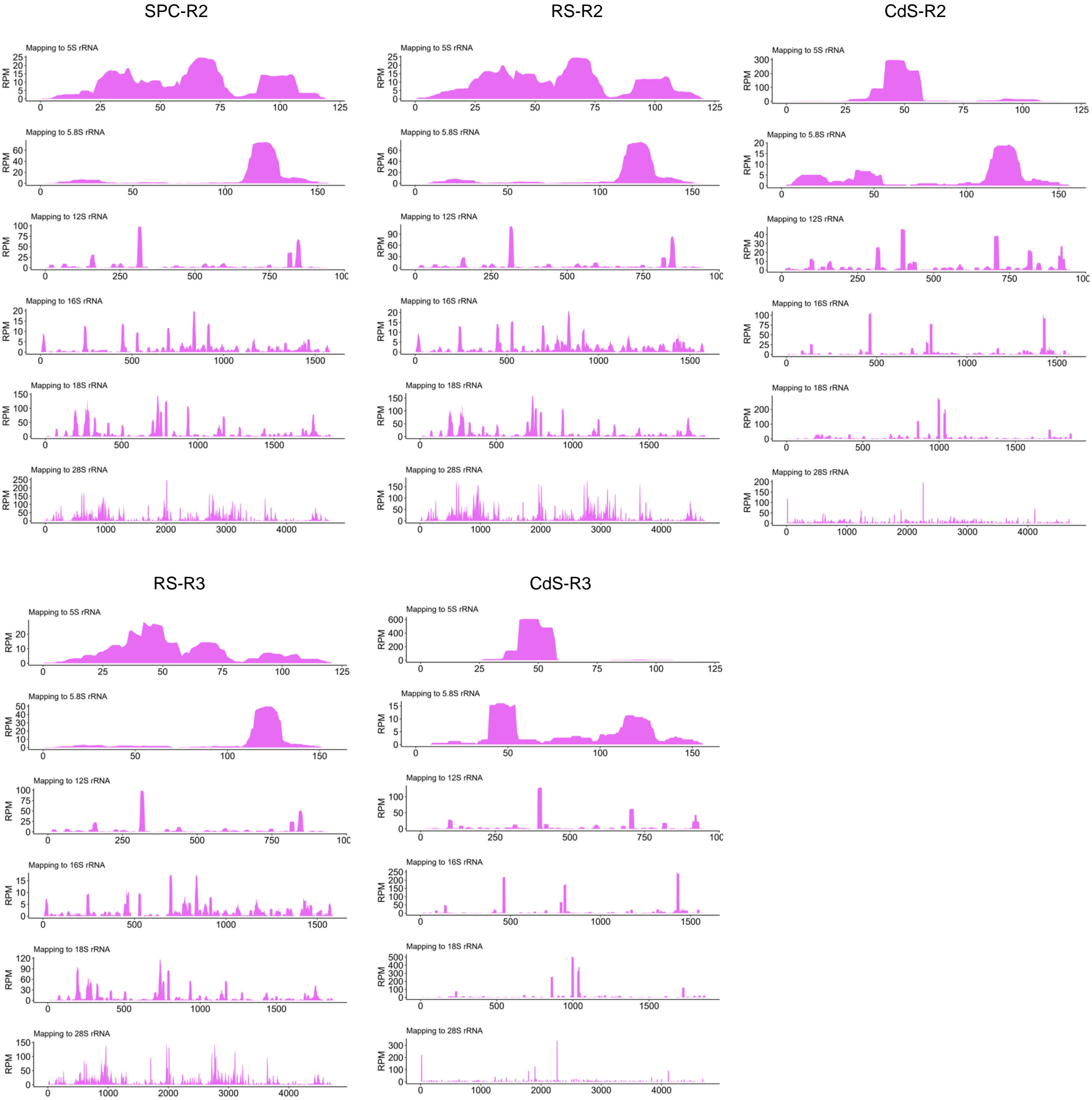



**B** Length-distribution profiles of rsRNAs

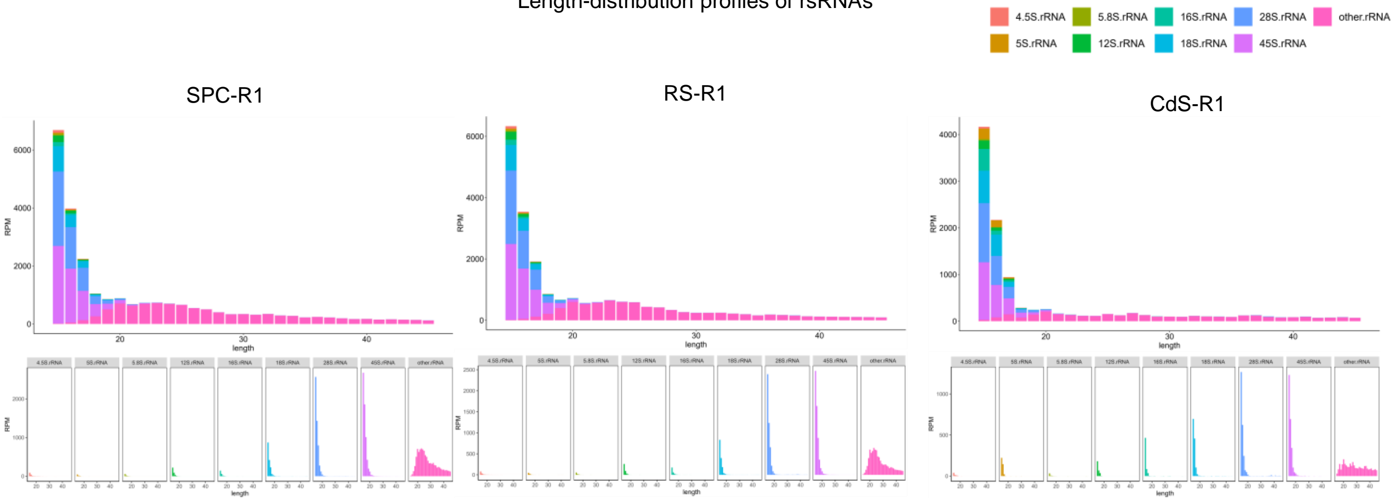

### Supplementary Figure S8

Co-abundance analysis of rsRNAs and tsRNAs

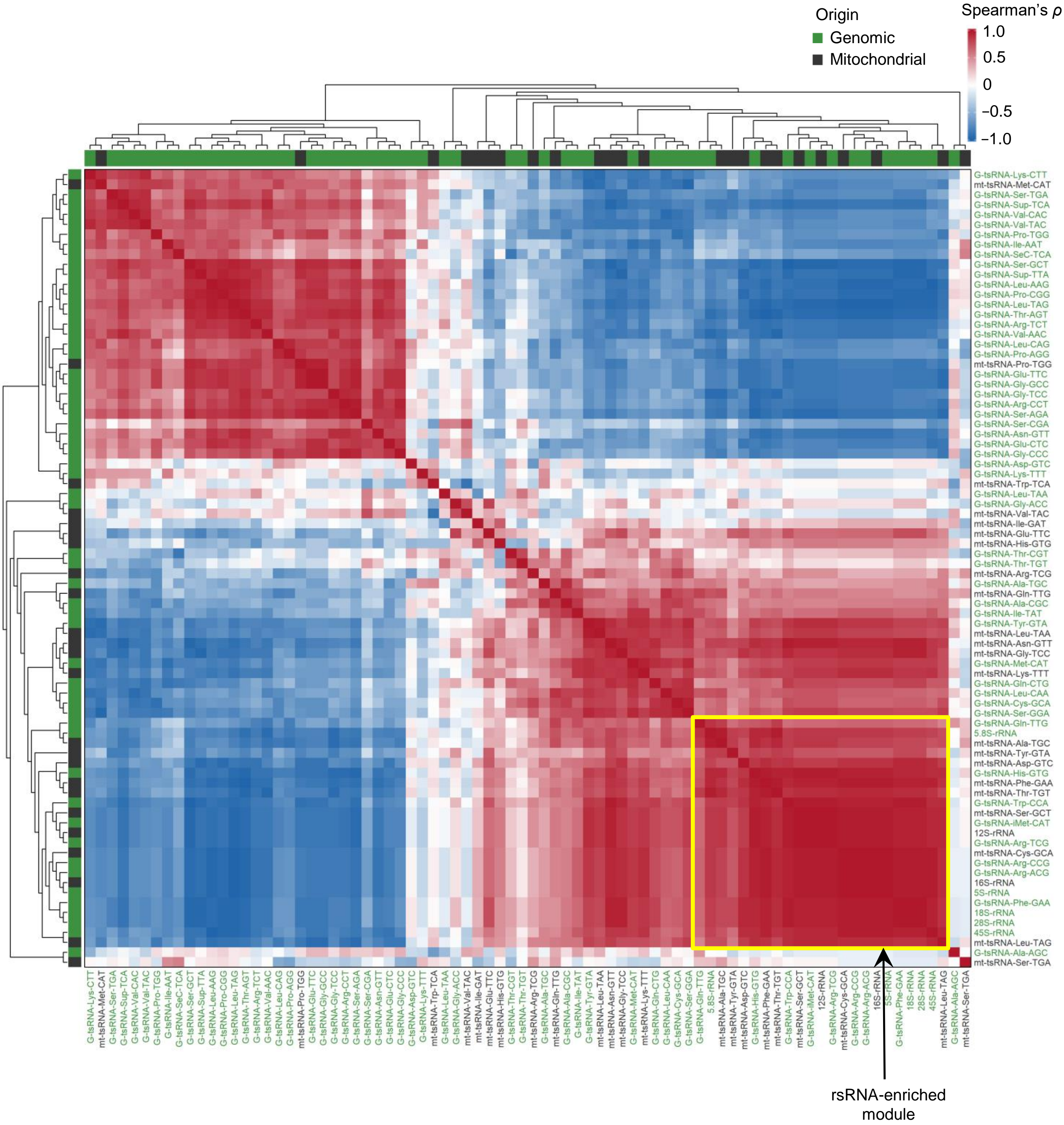

### Supplementary Figure S9

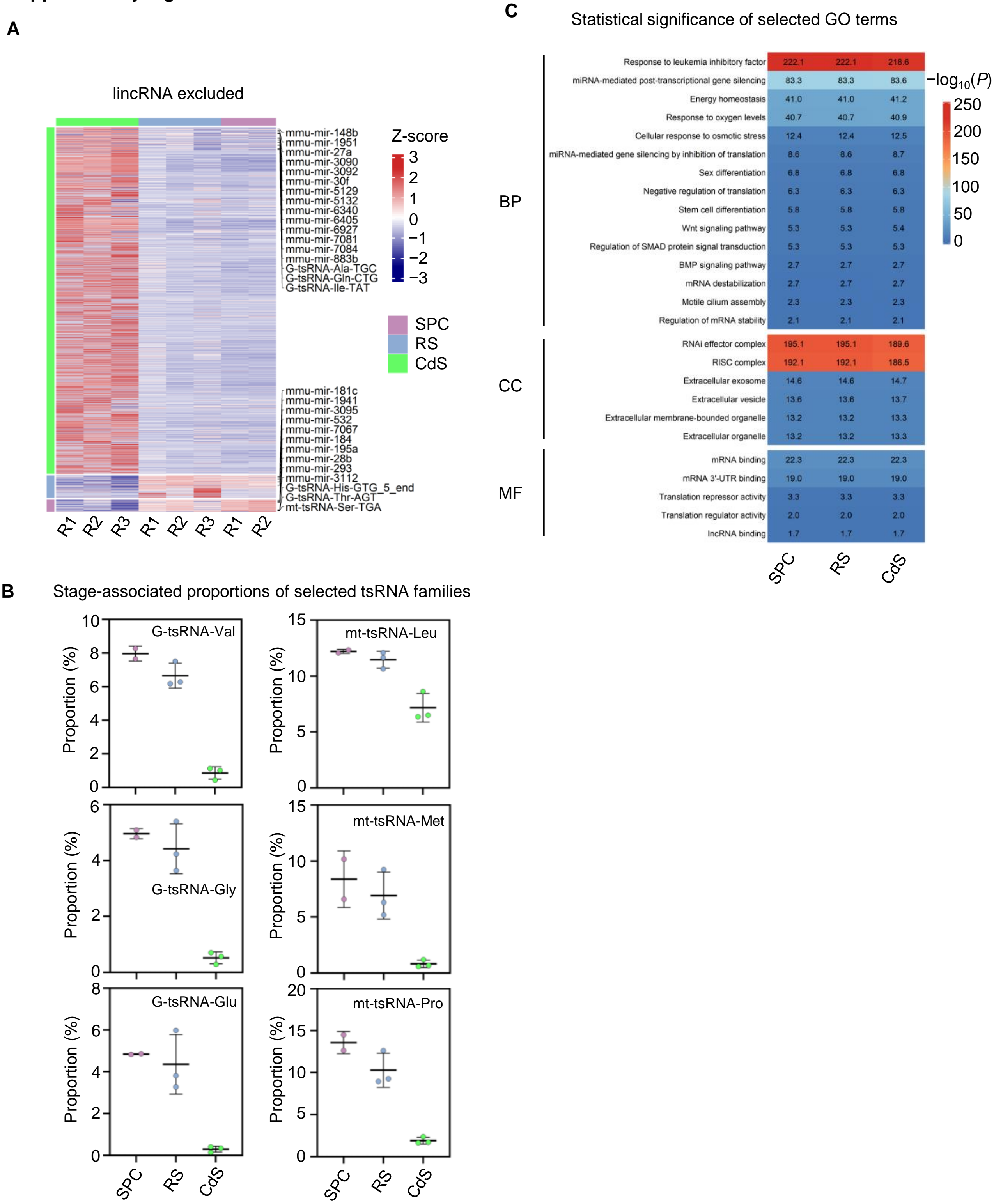

### Supplementary Figure S10

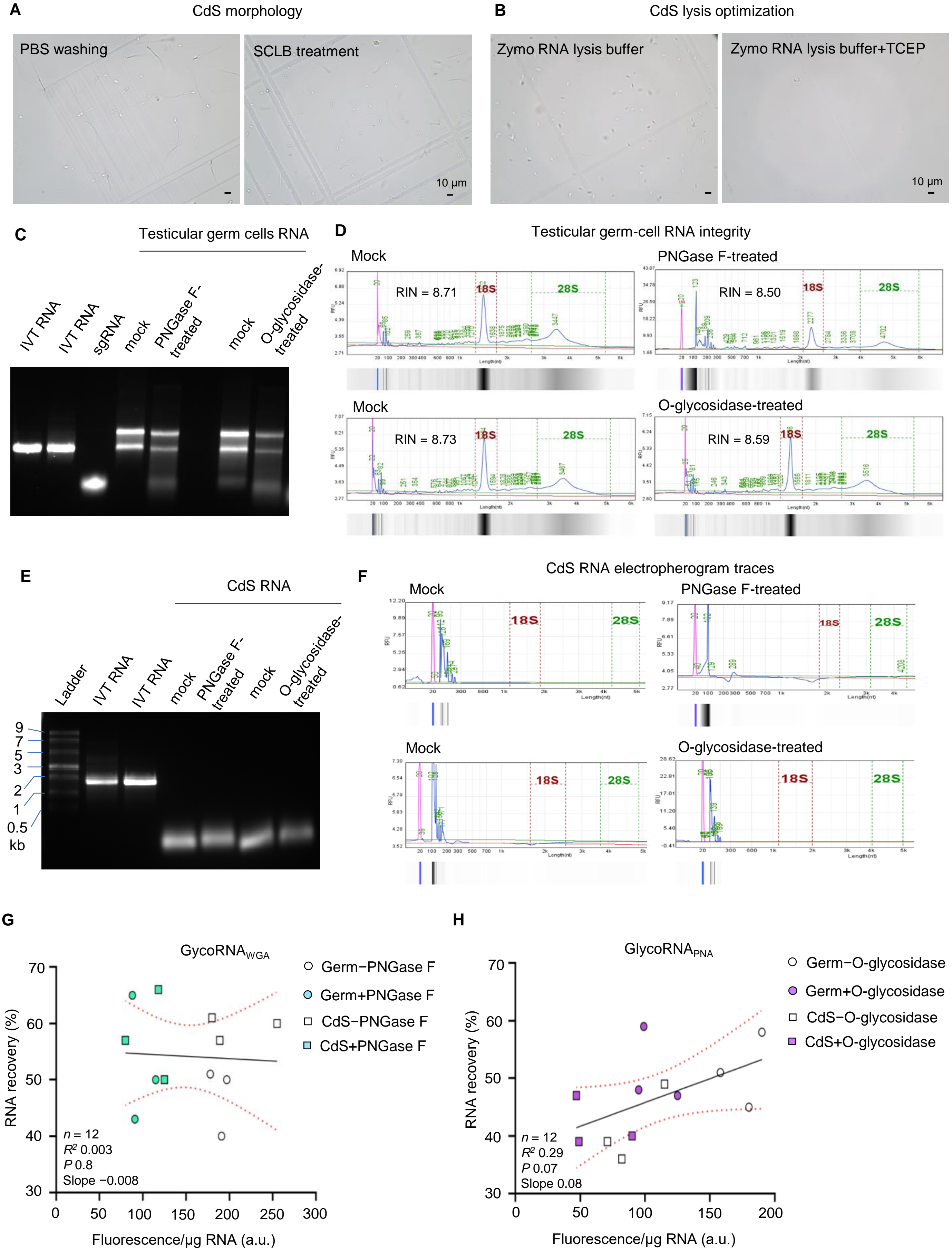

### Supplementary Figure S11

**A** Cell viability before RNA extraction

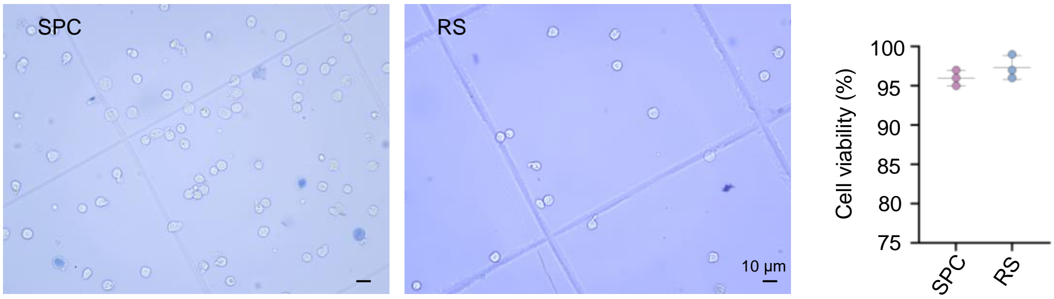


**B** RNA size fractionation

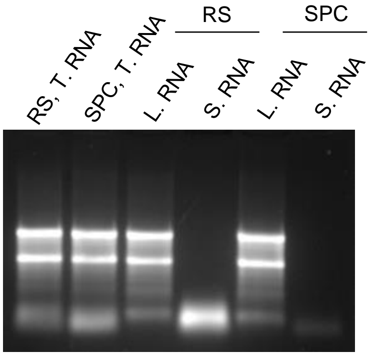


**C** Assessment of protein contamination

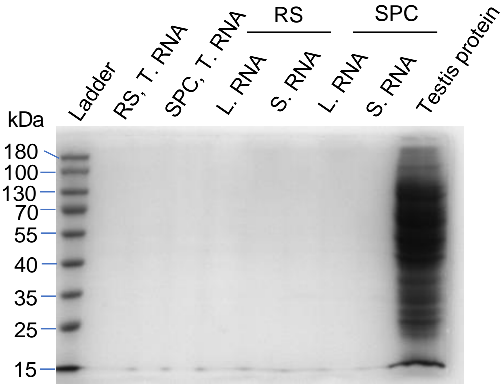


**D** Top 20 RNA-associated N-glycans in each cell type

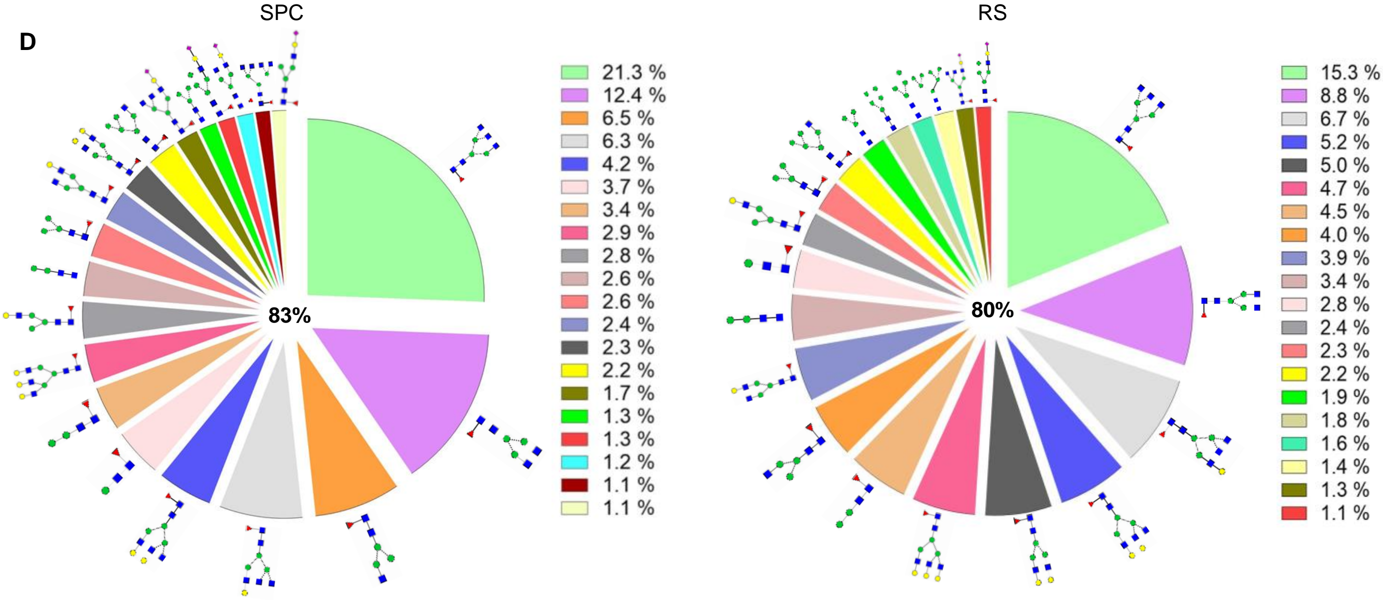

### Supplementary Figure S12

**A**

Quality control of eFluor 670 labeling and acrosomal status in cauda sperm

−RNase A pretreatment

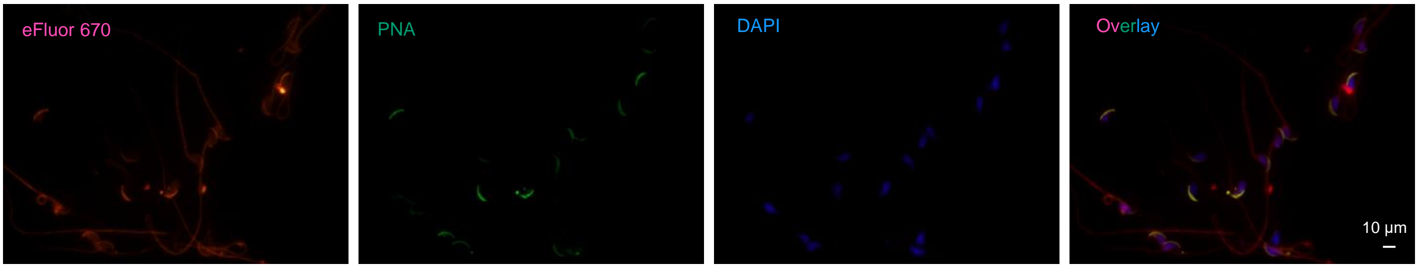



+RNase A pretreatment

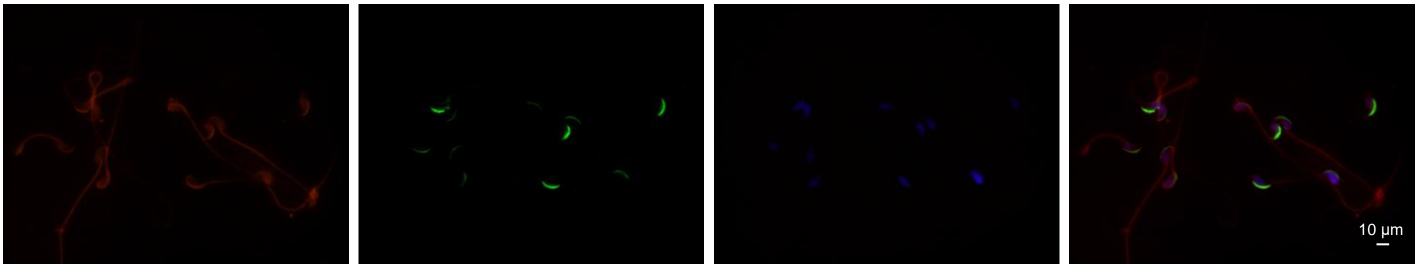



**B**

Sperm:BMDM ratio (1:1)

−RNase A pretreatment

+RNase A pretreatment

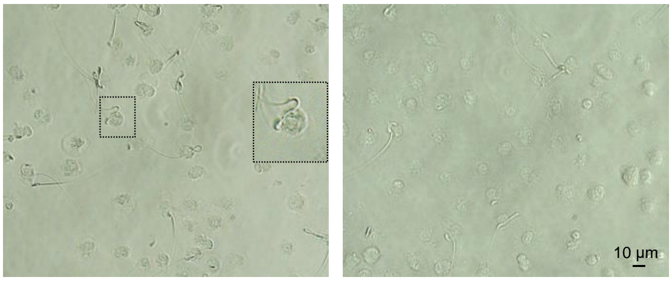



**C**

Cytochalasin D-treated BMDMs

Sperm:BMDM ratio (2:1)

−RNase A pretreatment

+RNase A pretreatment

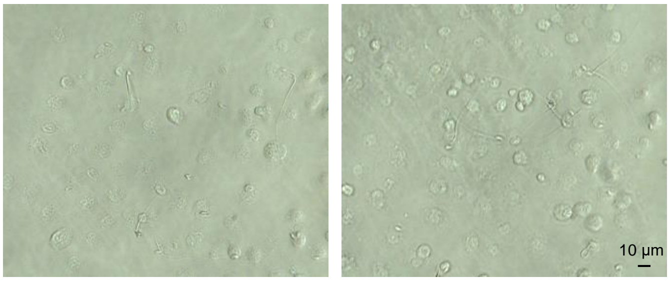



**D**

In vitro capacitation (30 min)
*High exposure*

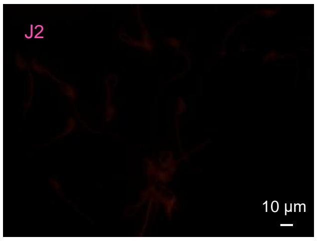



In vitro capacitation (60 min)
*High exposure*

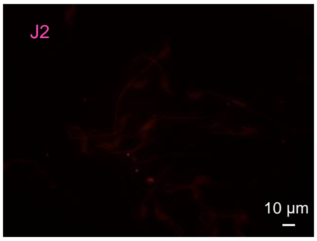



**E**

Sperm:BMDM co-culture for ELISA (24 hours)

−RNase A pretreatment

+RNase A pretreatment

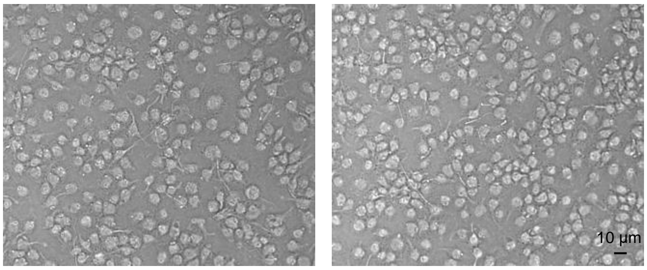

### Supplemental Information Titles and Legends

**Figure S1. Quality control of cauda sperm and testicular germ cells used for live J2 labeling, related to Figure 1**

(A) Representative brightfield images of Eosin-Nigrosin sperm vitality staining; dye exclusion indicates intact plasma membranes.

(B) Representative images of the hypo-osmotic swelling (HOS) assay followed by Coomassie Brilliant Blue R-250 staining; tail curling (arrow) indicates functional membrane integrity, and Coomassie staining (arrowhead) marks intact acrosomal contents.

(C) Representative PNA fluorescence images confirming acrosomal status.

(D) Quantification of sperm vitality, HOS reactivity, and acrosomal integrity from (A)–(C) ($n = 3$ independent replicates; 100 sperm scored per replicate; mean ± SD).

(E) Representative brightfield images of trypan blue-stained testicular germ cells at 0 and 120 min during live labeling under untreated (−RNase A) and RNase A-pretreated (+RNase A) conditions.

(F) Time-course quantification of testicular germ cell viability (%) from (E) (100 cells/condition/time point; $n = 3$; mean ± SD; two-way ANOVA with multiple comparisons; ns, not significant, $p > 0.05$).

**Figure S2. Lectin-directed proximity labeling of csRNAs in HeLa cells and testicular germ cells, related to Figure 2**

(A) Representative confocal images and single-cell fluorescence quantification (a.u.) of HeLa cells subjected to Btn-WGA-directed proximity labeling (strep-Cy3, red; DAPI, blue) versus −Btn-aniline and −$H_2O_2$ controls.

(B) Semi-dry northern blot analysis of total RNA (40 µg/lane) from Btn-WGA-labeled HeLa cells and Btn-WGA- or Btn-PNA-labeled testicular germ cells.

(C) Representative confocal images and single-cell fluorescence quantification (a.u.) of testicular germ cells following Btn-MAAII-directed proximity labeling, as in (A). SPC, spermatocyte; RS, round spermatid.

(D) RNA dot blot detection and integrated density quantification (a.u.) of biotinylated csRNAs from MAAII-directed labeling across conditions I-V, with UV total RNA loading control.

Confocal data represent three independent experiments (mean ± SD; one-way ANOVA; **** $p < 0.0001$). Dot blot data represent two independent experiments (mean ± SD).

**Figure S3. Reproducibility and biotype-resolved correlation analysis of AMOUR csRNA profiles, related to Figure 3**

(A) Pairwise scatter plots comparing $\log_2(\text{RPM} + 1)$ csRNA abundance between biological replicates within SPC ($n = 2$), RS ($n = 3$), and CdS ($n = 3$) (RNAs with RPM > 1 in both replicates).

(B) Biotype-resolved Pearson correlation heatmaps and hierarchical clustering for G-tsRNAs, miRNAs, rsRNAs, and piRNAs across SPC, RS, and CdS.

**Figure S4. SPORTS-generated abundance and read-length distribution profiles across germline and sperm-associated RNA datasets, related to Figure 3**

RPM-normalized read-length distributions (15-45 nt) for individual replicates of SPC ($n = 2$), RS ($n = 3$), and CdS ($n = 3$) csRNAs alongside re-analyzed SCLB-treated CdS, purified CD,[13] and cauda epididymosomal[12] small RNA datasets. Insets show rRNA mapping proportions and tRNA fragment subclassifications.

**Figure S5. Replicate-level composition, lincRNA-depleted intersections, and global abundance distributions of csRNAs, related to Figure 3**

(A) Stacked bar plots showing biotype counts of all detected csRNAs across individual biological replicates of SPC ($n = 2$), RS ($n = 3$), and CdS ($n = 3$).

(B) UpSet plot showing stage intersections of consistently detected csRNAs across SPC, RS, and CdS after excluding lincRNAs.

(C) Box-and-whisker plots of global $\log_2(\text{RPM} + 1)$ csRNA abundance distributions across replicates of SPC, RS, and CdS.

(D) Box-and-whisker plots showing $\log_2(\text{RPM} + 1)$ transcript-level abundance distributions across RNA biotypes in biological replicates of SPC ($n = 2$), RS ($n = 3$), and CdS ($n = 3$). Boxes denote median and interquartile range; whiskers denote data range. Two-sided Wilcoxon rank-sum test: ns, not significant; * $p < 0.05$; ** $p < 0.01$; *** $p < 0.001$; **** $p < 0.0001$.

(E) UpSet plot and Venn diagram depicting cross-study overlap among CdS csRNAs, SCLB-treated sperm, CD, and epididymosomal RNAs after excluding rsRNAs.

**Figure S6. Volcano plots of differentially abundant csRNAs across spermatogenic transitions, related to Figure 4**

Volcano plots displaying $\log_2$ fold change versus $-\log_{10}$ $p$ value for SPC→RS, RS→CdS, and SPC→CdS comparisons. Dashed lines indicate $|\log_2\text{FC}| = 2$ and $p = 0.05$; significantly gained and lost csRNAs are highlighted in color.

**Figure S7. SPORTS-resolved rsRNA mapping across additional replicates and fragment length distributions, related to Figure 5**

(A) RPM-normalized SPORTS coverage profiles of rsRNAs across rRNA categories for remaining biological replicates of SPC, RS, and CdS.

(B) RPM-normalized read-length distributions of rsRNAs in representative replicates of SPC (SPC-R1), RS (RS-R1), and CdS (CdS-R1).

**Figure S8. Expanded Spearman correlation matrix of genomic and mitochondrial tsRNAs and rsRNAs, related to Figure 5**

Expanded correlation heatmap identifying individual G-tsRNAs, mt-tsRNAs, and rsRNAs within the co-abundance module shown in Figure 5B. Fisher’s exact test confirms enrichment of rsRNAs (7/7; odds ratio = $\infty$; $p = 7.7 \times 10^{-5}$), depletion of G-tsRNAs (8/51; odds ratio = 0.18; $p = 1.6 \times 10^{-3}$), and neutral representation of mt-tsRNAs (8/22; odds ratio = 1.63; $p = 0.41$).

**Figure S9. Complementary lincRNA-depleted clustering, tsRNA family proportions, and GO significance profiles, related to Figure 6**

(A) Row-scaled Z-score heatmap of csRNA abundance across SPC ($n = 2$), RS ($n = 3$), and CdS ($n = 3$) following removal of lincRNAs.

(B) Proportional contribution (%) of additional G-tsRNA and mt-tsRNA families across SPC, RS, and CdS (individual replicates and mean ± SD).

(C) Heatmap of $-\log_{10} p$ values for the enriched GO terms shown in Figure 6D across SPC, RS, and CdS.

**Figure S10. Quality controls for sperm purification, head lysis, and RNA integrity prior to AquIRE, related to Figure 7**

(A) Representative brightfield images of CdS after two washes in 1× PBS versus 5 min treatment with somatic cell lysis buffer (SCLB), showing SCLB-induced head-tail dissociation.

(B) Representative brightfield images of CdS lysed in Zymo RNA lysis buffer without or with 100 mM TCEP, demonstrating complete sperm-head disruption upon TCEP addition.

(C and D) Denaturing 1% agarose-formaldehyde gel (2 µg/lane) (C) and Qsep100 electropherogram/RIN profiles (D) of testicular germ cell total RNA following mock, PNGase F, or O-glycosidase treatment alongside IVT RNA (1.8 kb) and sgRNA (100 nt) controls.

(E and F) Denaturing 1% agarose-formaldehyde gel (~600 ng/lane) (E) and Qsep100 electropherogram/RIN profiles (F) of CdS total RNA following mock, PNGase F, or O-glycosidase treatment.

(G and H) Simple linear regression of fluorescence intensity versus RNA recovery (%) across all samples ($n = 12$ per assay) for WGA-AquIRE (G) and PNA-AquIRE (H). Solid line, linear fit; dashed red lines, 95% confidence interval.

**Figure S11. Validation of testicular germ cell RNA fractionation, purity, and top N-glycan compositions for GlycanDIA, related to Figure 8**

(A) Representative brightfield images and viability quantification (% trypan blue-negative cells; 100 cells/replicate, $n = 3$, mean ± SD) of elutriated SPC and RS.

(B) Denaturing agarose gel verifying size fractionation of SPC and RS total RNA (T. RNA, 1.5 µg) into large (>200 nt; L. RNA, 3 µg) and small (<200 nt; S. RNA, 400 ng) RNA pools.

(C) Coomassie-stained SDS-PAGE gel assessing protein carryover across T. RNA (20 µg), L. RNA (15 µg), and S. RNA (5 µg) fractions from RS and SPC relative to adult mouse testis protein lysate (Lane 8).

(D) Relative abundance (%) of the top 20 small RNA-associated N-glycan compositions in SPC and RS, accounting for ~83% and ~80% of total N-glycan signal, respectively.

**Figure S12. Quality controls and complementary analyses of sperm-macrophage association and capacitation-induced csRNA remodeling, related to Figure 9**

(A) Fluorescence images of untreated (−RNase A) and RNase A-pretreated (+RNase A) CdS stained with eFluor 670 (red), PNA (green), and DAPI (blue) prior to BMDM co-culture.

(B) Representative brightfield images of BMDMs co-cultured with untreated or RNase A-pretreated CdS at a 1:1 ratio; inset shows a magnified view.

(C) Representative brightfield images of cytochalasin D-pretreated BMDMs co-cultured with untreated or RNase A-pretreated CdS at a 2:1 ratio.

(D) High-exposure confocal images of live J2 immunolabeling in CdS after 30 or 60 min of *in vitro* capacitation, confirming depletion of surface J2 signal.

(E) Representative brightfield images of untreated and RNase A-pretreated CdS co-cultured with BMDMs for 24 h, showing persistent surface association without extensive engulfment.
